# Dynamic Subunit Rewiring Drives DNA Loading and Activation of the Human SMC5/6 Complex

**DOI:** 10.64898/2026.12.29.771786

**Authors:** Jialu Li, Wei Huang, Jiaxuan Yang, Yuan Shi, Zhubing Shi

## Abstract

Structural maintenance of chromosomes (SMC) 5/6 complex is essential for DNA replication and repair, and its dysfunction is linked to developmental disorders and cancers. However, how SMC5/6 complex functions in these fundamental DNA processes remains elusive. Here, we present cryogenic electron microscopy structures of the human SMC5/6 complex in three distinct functional states: resting, primed, and DNA-clamped. The SMC5/6 complex transitions from the resting to primed state through rewiring of interactions between the NSMCE4A-tethered NSMCE1–NSMCE3 heterodimer and the SMC5–SMC6 ATPase heads, poising the complex for DNA loading. In the DNA-clamped state, asymmetric ATP hydrolysis is coordinated with opening of the interface between the SMC5 coiled-coil arm and the NSMCE1–NSMCE3 heterodimer, potentially facilitating DNA sliding. Disrupting either conformational state of the SMC5/6 complex abolishes its DNA-stimulated ATPase activity and causes chromosome segregation defects. Together, our work provides a mechanistic model for DNA loading and activation of the SMC5/6 complex, which is essential for genome maintenance.

## INTRODUCTION

Structural maintenance of chromosomes (SMC) complexes are essential for preserving genome organization and integrity across all domains of life^1–8^. In eukaryotes, this family comprises the HAWK-type cohesin and condensin, and the KITE-type SMC5/6 complex^9^. Cohesin and condensin govern higher-order chromosome architecture during interphase and mitosis, respectively. Cohesin also mediates sister chromatid cohesion, ensuring accurate chromosome segregation during cell division, and contributes to gene regulation by facilitating long-range chromatin interactions. In contrast, SMC5/6 complex primarily functions in DNA replication and repair, acting locally to safeguard genome integrity^10–12^. It promotes repair of DNA double-strand breaks through sister chromatid recombination, likely in coordination with cohesin^13,14^. During this process, the complex collaborates with Rrm3 and the Sgs1-Top3-Rmi1 complex to resolve recombination intermediates in yeast^15^. More recently, the mammalian SMC5/6 complex was shown to recruit the BLM–TOP3A–RMI1–RMI2 complex to resolve transcription–replication conflicts^16^. Dysfunction of SMC5/6 complex leads to chromosome missegregation and genome rearrangement^13,17^, and is associated with developmental disorders and tumorigenesis linked to chromosomal instability^18–21^. Additionally, SMC5/6 complex contributes to host defense by silencing episomal viral DNA, including that of hepatitis B virus and human immunodeficiency virus 1^22–25^. Despite these advances, the molecular mechanisms underlying SMC5/6 functions in these diverse physiological and pathologic contexts remain incompletely understood.

SMC5/6 complex consists of two SMC ATPases, SMC5 and SMC6 (referred to κ-SMC and ν-SMC, respectively) and four non-SMC element proteins (NSE1–4 in yeast and NSMCE1– 4 in mammals)^26^ (Figure 1A). SMC proteins SMC5 and SMC6 share a conserved architecture comprising N- and C-terminal split ATPase subdomains, a central hinge domain, and two extended coiled-coil domains. In each SMC, coiled coils fold back at the hinge to form an elongated arm that brings the split ATPase subdomains together to form a functional ATPase “head”. SMC5 and SMC6 heterodimerize through their hinge domains, while their heads are bridged by the kleisin subunit NSE4, forming a tripartite ring^27,28^. NSE4 engages the SMC5 head through its C-terminal winged helix domain (WHD) and the SMC6 coiled-coil “neck” via its N-terminal helix-turn-helix (HTH) domain, and recruits KITE subunits NSE1 and NSE3^29,30^. NSE1 and NSE3, each of which possesses two WHDs—WHD-A and WHD-B, dimerize and bind to the central region of NSE4. Notably, NSE1 contains a RING domain and exhibits E3 ubiquitin ligase activity^31^. The SMC5/6 complex also includes the SUMO E3 ligase NSE2^32–35^, which binds to the SMC5 coiled-coil arm^36^. In addition, the functions of the SMC5/6 complex are regulated by two extra NSE proteins—NSE5 and NSE6 in budding yeast and their mammalian counterparts, SMC5/6 localization factor 1 (SLF1) or SUMO-interacting motif-containing protein 1 (SIMC1) and SLF2^37–39^. In budding yeast, NSE5 and NSE6 incorporate into the six-subunit SMC5/6 complex to form a holo-complex^35,40^, and they are essential for DNA topological entrapment by the SMC5/6 complex but negatively regulate its ATPase and loop extrusion activities^41–45^. In mammalian cells, SLF1 and SIMC1 are alternative regulators and function in non-overlapping processes^38,39,46^.

**Figure 1.**
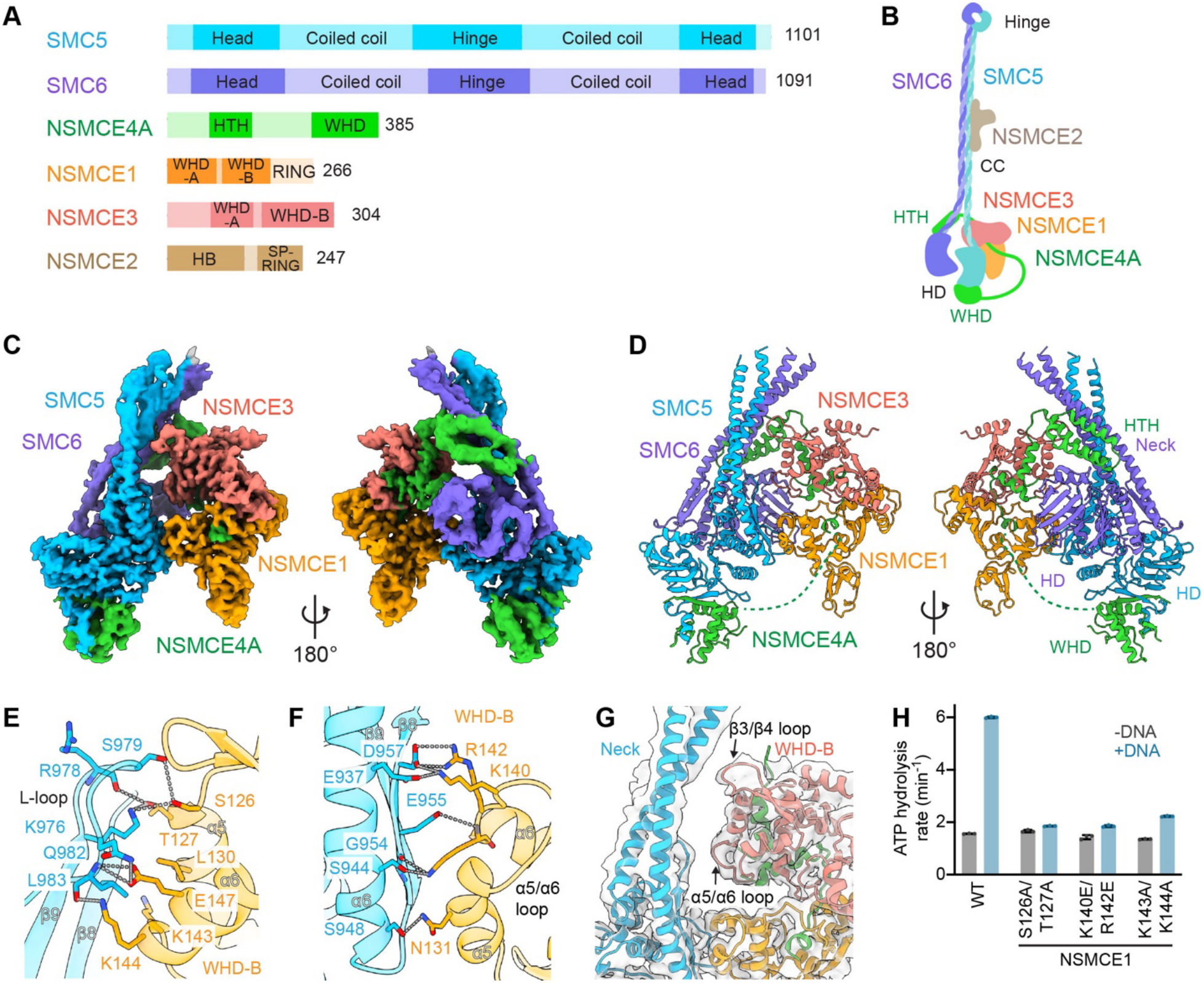
Cryo-EM structure of the human SMC5/6 complex in the resting state. **(A)** Domain organization of individual subunits within the human SMC5/6 complex. Abbreviations: CC: coiled coil; HB: helical bundle; HD: head domain; HTH: helix-turn-helix; WHD: winged helix domain. (B) Schematic illustration of the human SMC5/6 complex in the resting state. (C) Cryo-EM density map of the human SMC5/6 complex in the resting state, with two views. SMC5, SMC6, NSMCE1, NSMCE3 and NSMCE4A are colored cyan, slate, green, orange and salmon, respectively. (D) Structural model of the human SMC5/6 complex in the resting state, with two views shown in cartoon representation. Dashed lines indicate the disordered linker of NSMCE4A. (E) Close-up views of interfaces between the NSMCE1 L-loop and SMC5 in the resting state. Interface residues are highlighted with sticks. Gray dashed lines indicate inter-residue contacts. (F) Additional contacts between NSMCE1 and SMC5, involving the α5 and α6 helices, and the α5/α6 loop. (G) The NSMCE3 WHD-B is close to the SMC5 neck. The cryo-EM density is colored transparent gray. (H) ATPase activities of wild-type (WT) and interface mutants of the human SMC5/6 complex were measured in the absence and presence of DNA. Data are represented as mean ± SD from independent measurements (n = 3).

Recently, cryo-EM structures of the budding yeast SMC5/6 complex in apo, DNA-bound and NSE5–NSE6-bound states were reported^47–50^, providing important insights into how the complex is assembled and how it clamps DNA. However, the mechanism underlying the activation and DNA loading of the SMC5/6 complex remains incompletely understood. Moreover, the extent to which these structural features in the yeast complex are conserved in the mammalian SMC5/6 complex remains unclear. Here, we determined cryogenic electron microscopy (cryo-EM) structures of the human SMC5/6 complex in multiple functional states. These structures define key inter-subunit interfaces of the human SMC5/6 complex in resting, primed, and DNA-clamped states and reveal inherent conformational dynamics and state transitions associated with ATP/DNA binding and ATP hydrolysis. Notably, the asymmetric ATP hydrolysis is coupled to the opening of the SMC5–NSMCE1/3 interface in the DNA-clamped state. Comparative structural analysis further reveals both conserved and divergent features between the yeast and human SMC5/6 complexes, offering insights into their evolution. Interface mutations across each captured state impair SMC5/6 activation and compromise chromosome stability. Overall, our work provides a structural framework for understanding the functions of the SMC5/6 complex in genome maintenance.

## RESULTS

### The human SMC5/6 complex exists in two distinct states

To study the structures of the human SMC5/6 complex, we co-expressed its six components, including SMC5, SMC6, NSMCE1, NSMCE2, NSMCE3, and NSMCE4A, as well as its ATPase-deficient mutant (SMC5/6^EQ^), in insect cells and co-purified the complexes, which exhibited homogeneity on the gel filtration column (Figures S1A and S1B). Purified human SMC5/6 complex had basal ATPase activity, and this activity was stimulated more than threefold by short double-stranded DNA (dsDNA) (Figure S1C), consistent with DNA-dependent activation of the budding yeast SMC5/6 complex^41,42^.

To capture distinct conformational states during ATP hydrolysis, the purified human SMC5/6 complex was incubated with ATP in the absence or presence of dsDNA and subjected to cryo-EM analyses. 2D classification analysis showed that, similar to the yeast homolog^47^, the human SMC5/6 complex adopts an elongated architecture (Figure S2A), with a flexible “stem” corresponding to the coiled-coil arms of SMC5 and SMC6. We focused subsequent analyses on the more structurally defined head region. 2D classification of the head region showed that the overall conformations of the human SMC5/6 complex in the presence of ATP were not affected by DNA (Figure S2B). 3D reconstruction of the human SMC5/6 complex yielded two maps corresponding to different conformational states, with overall resolutions of 3.4 Å and 3.3 Å, respectively (Figure S2). We docked the AlphaFold-predicted domain structures of the human SMC5/6 complex subunits to the cryo-EM maps and built and refined the models in each state (Table S1). For SMC proteins with low resolution in two structures, we used NSMCE4A to distinguish the SMC5 and SMC6 heads. The structure of the human SMC5/6 complex in one state closely resembles the reported low-resolution structure of the yeast complex^47^ (Figure 1). Given that this conformation of the yeast SMC5/6 complex was captured in the absence of any nucleotide or nucleic acid, we termed it “resting state”. The complex structure in the other state is markedly distinct, characterized by a pronounced rotation of the NSMCE1–NSMCE3 heterodimer and designated “primed state” (Figure 2; see below). Clear nucleotide density was identified in the primed state (Figure S2I). However, no DNA density was observed in either state, possibly due to transient, unstable DNA binding to the SMC5/6 complex under the experimental conditions. 3D variability analyses revealed substantial conformational dynamics in both states (Movies S1 and S2).

**Figure 2.**
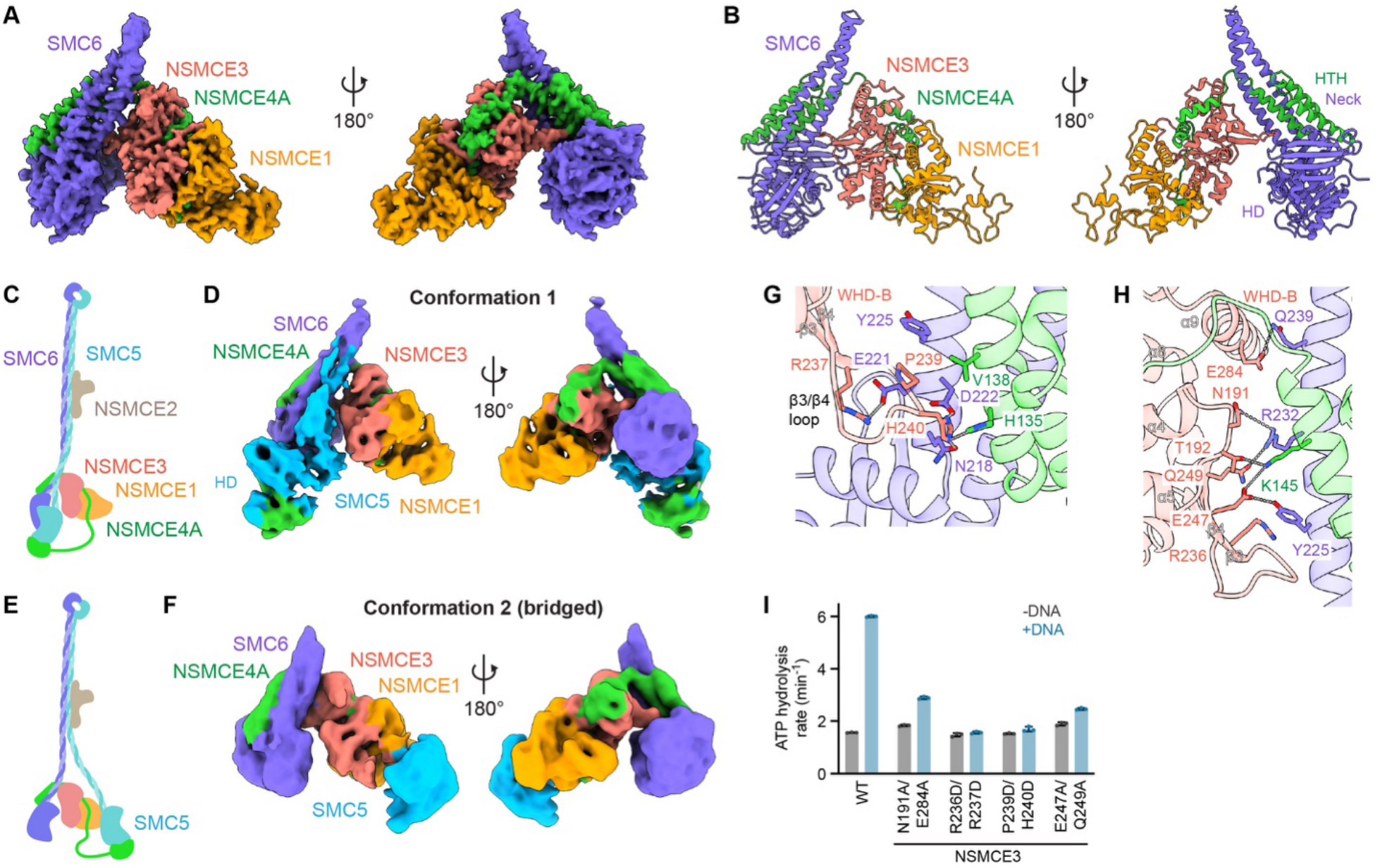
Cryo-EM structure of the human SMC5/6 complex in the primed state. (A) Cryo-EM map of the human SMC5/6 complex in the primed state, with two views. (B) Structural model of the human SMC5/6 complex in the primed state, with two views shown in cartoon representation. (C and D) Schematic illustration (C) and cryo-EM map (D) of the human SMC5/6 complex in the primed state with conformation 1. (E and F) Schematic illustration (E) and cryo-EM map (F) of the human SMC5/6 complex in the primed state with conformation 2. (G) Close-up views of the interface between the NSMCE3 β3/β4 loop and the SMC6–NSMCE4A module in the primed state. Interface residues are shown in sticks. Gray dashed lines indicate inter-residue contacts. (H) Additional contacts between NSMCE3 and the SMC6–NEMCE4A module, (I) ATPase activities of wild-type and interface mutants of the human SMC5/6 complex measured in the absence and presence of DNA. Data are represented as mean ± SD from independent measurements (n = 3).

### Structure of the human SMC5/6 complex in the resting state

In the resting state, SMC5 and SMC6 heads are nonengaged (Figures 1B–1D). The SMC6 head dynamically swings around SMC5, exhibiting lower resolution than other regions (Movie S1). The kleisin subunit NSMCE4A bridges the SMC5–SMC6 and the NSMCE1–NSMCE3 heterodimers. Specifically, the N-terminal HTH domain of NSMCE4A engages the SMC6 neck, while its central flexible region threads through the NSMCE1–NSMCE3 heterodimer, positioning the latter in proximity to SMC5. The C-terminal WHD of NSMCE4A interacts with the SMC5 head, thereby closing the ring and allowing it to adopt a relatively compact conformation. However, the NSMCE4A linker that connects the NSMCE1–NSMCE3 dimer and the SMC5 head is disordered. In this resting state, the NSMCE4A-bound NSMCE1–NSMCE3 dimer has direct contacts with the SMC5 head and adjacent coiled coils, but does not directly interact with SMC6. During the preparation of our manuscript, Cheng *et al*. reported the structure of the human SMC5/6 complex in the resting state bound to Cullin-RING ubiquitin ligase 4 (CRL4) and the hepatitis B virus HBx protein^51^, in which the SMC6 head is stabilized by CRL4 and HBx, whereas the rest of the SMC5/6 complex was resolved at low resolution, further supporting that the SMC6 head is flexibly tethered to the rigid part.

In the resting state, the primary interaction between the NSMCE1–NSMCE3 dimer and SMC5 is mediated by the NSMCE1 WHD-B and the SMC5 head. Specifically, the α5 and α6 helices of NSMCE1 WHD-B pack against the β8–β9 sheet, its flanking loops, and the head-proximal coiled-coil region of SMC5 (Figures 1E and 1F). The loop immediately following the β9 strand of SMC5, termed the L-loop (Figure 1E), corresponds to the F-loop of SMC1 in cohesin and the W-loop of SMC4 in condensin, which mediate HAWK subunit binding to the κ-SMC head in those complexes^47,52,53^. The SMC5 L-loop forms extensive hydrogen-bonding and hydrophobic contacts with NSMCE1. The SMC5–NSMCE1 interface is further reinforced by intermolecular hydrogen bonds and electrostatic interactions between the α6 helix and β8 strand of SMC5 and the NSMCE1 WHD-B (Figure 1F). In addition, the α5/α6 and β3/β4 loops of the NSMCE3 WHD-B lie adjacent to the coiled-coil neck of SMC5, which likely stabilizes the docking of the NSMCE1– NSMCE3 dimer onto SMC5 (Figure 1G).

To assess the functional relevance of the resting-state SMC5–NSMCE1 interface, we generated structure-guided NSMCE1 mutants targeting key residues involved in hydrogen bonding and electrostatic interactions and purified the corresponding SMC5/6 complexes (Figure S1D). The hydrogen-bond-disrupting mutations S126A/T127A and K143A/K144A and the charge-reversal mutation K140E/R142E of NSMCE1 did not affect the complex assembly and retained basal ATPase activity of the SMC5/6 complex but diminished the DNA-stimulated ATPase activity (Figure 1H). These results indicate that the SMC5–NSMCE1 interface in the resting state is dispensable for intrinsic ATP hydrolysis but important for efficient activation of the SMC5/6 complex by DNA.

Comparison with the structural model of the yeast complex in the resting state^47^ revealed more extensive and specific contacts between the SMC5 head and the NSMCE1 WHD-B in the human complex (Figures S3A–S3C). In yeast, NSE1 engages the SMC5 head through a relatively limited interface dominated by hydrophobic contacts with a few hydrogen bonds, whereas in the human complex, NSMCE1 forms relatively extensive contacts with the SMC5 head, which is further reinforced by electrostatic interactions. Sequence alignment revealed that although the leucine residue within the L-loop of SMC5 is conserved^47^, the majority of residues at the interface are not conserved in humans and yeast, suggesting co-evolution of SMC5 and NSE1/NSMCE1 (Figures S4A and S4B).

### Structures of the human SMC5/6 complex in the primed state

In the primed state, cryo-EM reconstruction resolved the SMC6 head and adjacent coiled coils, along with NSMCE1, NSMCE3, and NSMCE4A, whereas the SMC5 density was not well defined (Figures 2A and 2B). Nevertheless, weak and variable densities were observed adjacent to either the SMC6 head or the NSMCE1–NSMCE3 dimer in 2D class averages (Figure S2B), likely corresponding to the SMC5 head and indicating that SMC5 undergoes conformational sampling. Further heterogeneous refinement and 3D classification yielded two maps with additional density either near the SMC6 head (conformation 1) or proximal to NSMCE1 (conformation 2) at 6.5 and 4.7 Å, respectively (Figures 2C–2F). In conformation 1, both the SMC5 head and the NSMCE4A WHD could be reliably fitted (Figures 2C, 2D and S3D–S3F). In this conformation, SMC5 and SMC6 heads adopt a juxtaposed configuration (Figures 2C and 2D). NSMCE3 contacts SMC5, SMC6, and the bound NSMCE4A HTH domain. In conformation 2, SMC5 and SMC6 heads are separated but bridged by the NSMCE1–NSMCE3 dimer, with NSMCE1 and NSMCE3 contacting SMC5 and SMC6, respectively (Figures 2E and 2F).

In this primed state, the NSMCE1–NSMCE3 dimer contacts the SMC6 neck region. NSMCE3, rather than NSMCE1, contacts a composite surface formed by SMC6 and NSMCE4A. The β3/β4 loop of NSMCE3 plays a central role in this interaction (Figure 2G). Residues P239 and H240 in the β3/β4 loop form hydrogen bonds and hydrophobic interactions with the SMC6 neck and the NSMCE4A HTH domain. Additional contacts with SMC6 and NSMCE4A are mediated by the β3 and β4 strands, the α4/α5 loop, and the α9 helix of NSMCE3 (Figure 2H). This interface is stabilized by a dense network of hydrogen bonds. Residues involved in the interaction between NSMCE3 and SMC6–NSMCE4A are only partially conserved in humans and yeast, further suggesting evolutionary divergence (Figures S4C–S4E).

We designed interface mutations in NSMCE3 to validate the functional importance of its association with the SMC6–NSMCE4A module. NSMCE3 mutations N191A/E284A and E247A/Q249A were designed to disrupt hydrogen bonds with SMC6, while R236D/R237D and P239D/H240D were designed to perturb electrostatic, cation-π, or hydrophobic interactions with SMC6 and NSMCE4A. While all four NSMCE3 mutants assembled into intact complexes and retained normal basal ATPase activity, they exhibited impaired or abolished DNA-stimulated ATPase activity (Figures 2I and S1D), indicating that the NSMCE3 and SMC6–NSMCE4A interface in the primed state is also critical for DNA-dependent activation of the SMC5/6 complex.

### Dynamic conformations of the human SMC5/6 complex in the DNA-clamped state

ATP hydrolysis is required for the chromosome association of SMC5/6 complex^40^. To capture the DNA-bound state, we prepared the cryo-EM sample by incubating the purified human SMC5/6^EQ^ complex with DNA and ATP. Unlike the aforementioned samples, the elongated configuration was not resolved in 2D classification, suggesting that the coiled-coil arms of SMC5 and SMC6 are separated and hence flexible in this state (Figure S5A). The conformations of the DNA-bound SMC5/6 complex exhibit heterogeneity, so we classified the particles into three reconstructions with overall resolutions of 3–3.1 Å (Figure S5; Table S2).

As shown in the reported structure of the yeast complex^48^, the simultaneous binding of ATP and DNA promotes engagement of SMC5 and SMC6 heads in the human SMC5/6 complex (Figures 3A–3C). DNA is clamped within a chamber formed by the SMC5–SMC6 and NSMCE1–NSMCE3 dimers, which are tethered by NSMCE4A. Notably, the human SMC5/6 complex remains highly dynamic in this DNA-clamped state. 3D variability analysis revealed motion of the NSMCE1–NSMCE3 dimer and the SMC5 coiled-coil arm (Movie S3). The SMC6–NSMCE4A module maintains stable interaction with NSMCE3, whereas the SMC5 joint binds to the NSMCE1–NSMCE3 dimer more dynamically, with this interface transitioning between closed and open conformations. This closed-to-open transition of the SMC5 and NSMCE1–NSMCE3 contact is coupled to coordinated movements of both the NSMCE1–NSMCE3 dimer and the bound DNA (Movie S3).

**Figure 3.**
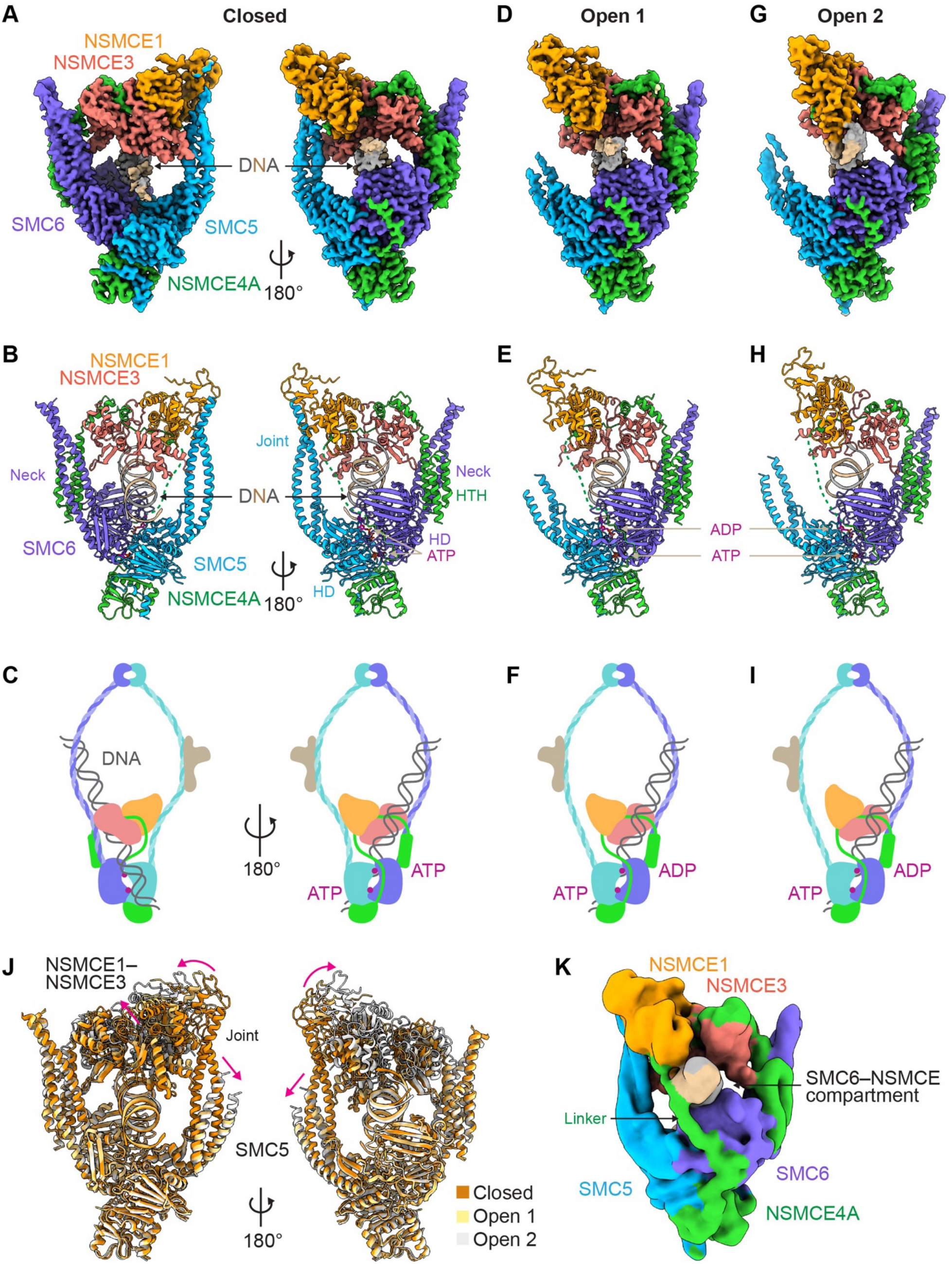
Structural dynamics of the human SMC5/6 complex in the DNA-clamped state. (A) Cryo-EM map of the human SMC5/6 complex in the DNA-clamped state with closed conformation. Two strands of the DNA are colored gray and tan, respectively. (B) Structure of the human SMC5/6 complex in the DNA-clamped state with closed conformation in cartoon representation. Dashed lines indicate the disordered linker of NSMCE4A. (C) Schematic illustration of the human SMC5/6 complex in the DNA-clamped state with closed conformation. (D–F) Cryo-EM map (D), structure (E), and schematic illustration (F) of the human SMC5/6 complex in the DNA-clamped state with open conformation 1. (G–I) Cryo-EM map (G), structure (H), and schematic illustration (I) of the human SMC5/6 complex in the DNA-clamped state with open conformation 2. (J) Structure superimposition of the human SMC5/6 complex with three conformations in the DNA-clamped state. Structures in the closed conformation and in open conformations 1 and 2 are colored orange, yellow, and light gray, respectively. Arrows indicate the motion of the SMC5 coiled-coil arm and the NSMCE1–NSMCE3 dimer during the conformational transition. (K) Low-pass filtered cryo-EM map (10 Å) of the human SMC5/6 complex in the DNA-clamped state with closed conformation.

In the closed conformation of the DNA-clamped state, DNA is clamped by the engaged SMC5–SMC6 heads and the WHDs of the NSMCE1–NSMCE3 dimer, while the NSMCE1– NSMCE3 dimer is positioned by SMC5 and SMC6 coiled-coil arms, including the necks and joints, as well as the NSMCE4A HTH domain. Consequently, the SMC5–SMC6 and NSMCE1–NSMCE3 dimers constitute a fully closed DNA-clamping chamber (Figures 3A–3C). In the two open conformations, density for the SMC5 neck and joint was not fully resolved, although DNA remains engaged by the SMC5–SMC6 heads and the NSMCE1–NSMCE3 dimer (Figures 3D–3I). The dissociation of SMC5 coiled coils relieves restraints on the NSMCE1–NSMCE3 dimer in the open conformations, thereby increasing their conformational flexibility. By superimposing three structures of the DNA-clamped SMC5/6 complex aligned at the SMC heads, we detected outward movement of both the SMC5 coiled coils and the NSMCE1–NSMCE3 dimer following its transition from closed to open conformations (Figure 3J; Movie S3). These observations indicate that the SMC5/6 complex retains substantial conformational plasticity even in the presence of DNA and that DNA clamping does not require full closure of the central chamber. Unlike the straight conformation of SMC6, the bent head-proximal coiled-coil region of SMC5 likely enhances the conformational flexibility of SMC5 when unrestrained by the NSMCE1–NSMCE3 dimer.

Low-pass filtered cryo-EM map further showed that DNA is physically enclosed within a compartment formed by the SMC6 head and neck, NSMCE1, NSMCE3, and NSMCE4A, designated SMC6–NSMCE compartment (Figure 3K). The linker of NSMCE4A, located between the NSMCE1–NSMCE3-binding segment and the C-terminal WHD and unresolved in the resting and primed states, is in proximity to DNA. This linker is enriched in positively charged residues (Figure S4D) and makes direct contact with the DNA backbone. Importantly, with NSMCE4A tethering, DNA remains entrapped in the SMC6–NSMCE compartment regardless of whether the gate between the NSMCE1–NSMCE3 dimer and the SMC5 coiled coils is closed or open.

### Asymmetric ATP hydrolysis by the human SMC5/6 complex

We unambiguously modeled nucleotides in all three structures of the DNA-clamped SMC5/6 complex (Figures 4A–4C and S5J). Two nucleotides are bound at the SMC5–SMC6 head interface, but with distinct modes in the three conformations. The ATP, which interacts with the SMC5 Walker A and B motifs and is thereby designated the SMC5 side, is well resolved in all three structures. A magnesium ion is clearly observed, coordinated by the β- and γ-phosphates of ATP and residues S87 and Q181 of SMC5. The mutated catalytic residue E1020Q in the Walker B motif of SMC5 is positioned near but slightly offset from the γ-phosphate of ATP, consistent with a state poised for catalysis. In contrast, the γ-phosphate of ATP on the SMC6 side is not well resolved, and no density corresponding to a coordinating magnesium ion is present. Specifically, in the fully closed DNA-clamped conformation, weak density for the γ-phosphate of ATP is visible, suggesting that a portion of ATP was hydrolyzed during sample preparation (Figure 4A). In contrast, in two open conformations, ATP’s γ-phosphate is absent, indicating that ATP was completely hydrolyzed, so we assigned an ADP molecule (Figures 4B and 4C). Based on these observations, we concluded that these three snapshots of the DNA-clamped SMC5/6 complex capture intermediate states during DNA-stimulated ATP hydrolysis, and the differential occupancy of ATP/ADP and magnesium between the two SMC heads supports a sequential, two-step mechanism of ATP hydrolysis.

**Figure 4.**
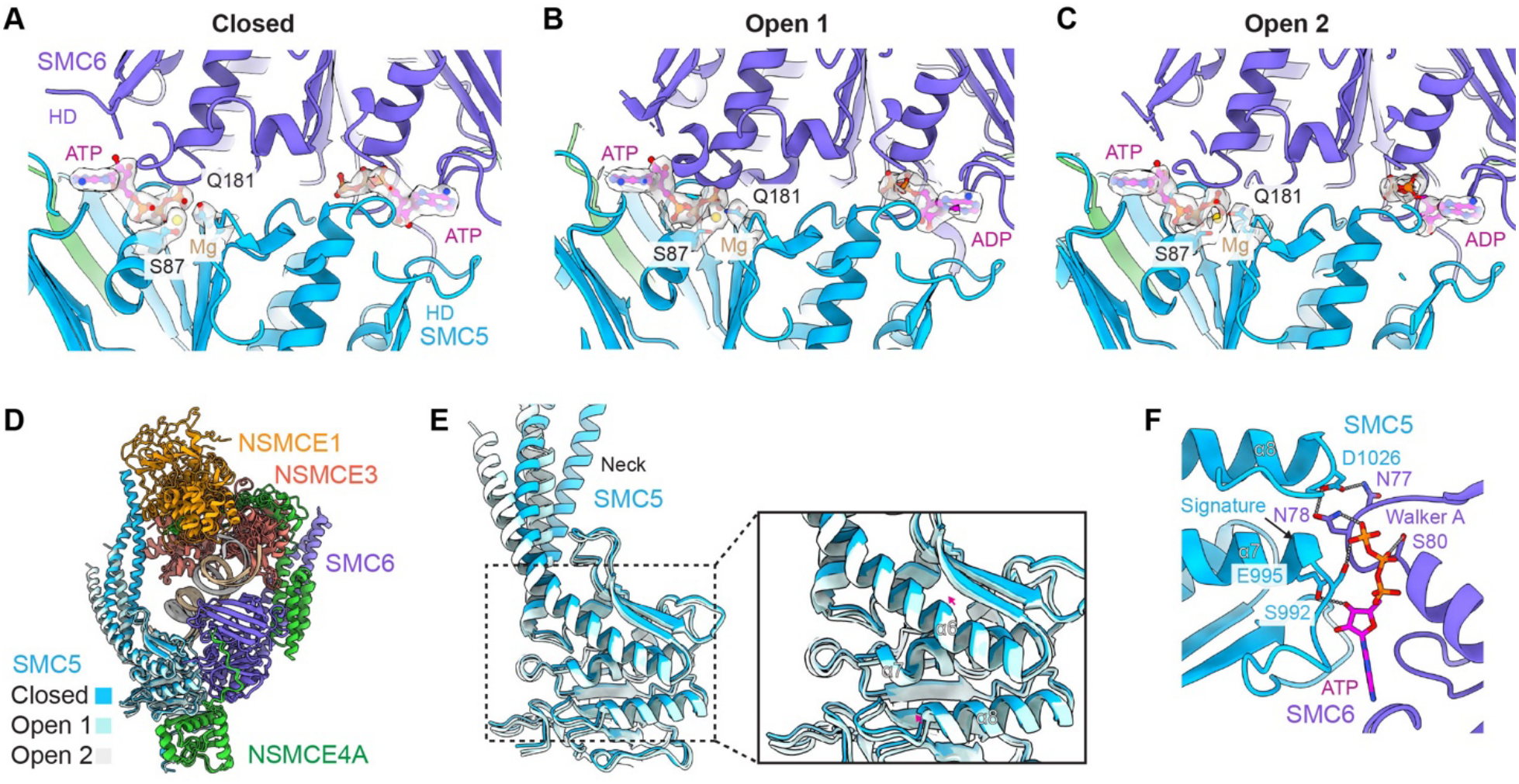
Nucleotide binding of the human SMC5/6 complex in the DNA-clamped state. (A–C) Close-up view of nucleotide-binding sites at the engaged SMC5–SMC6 heads in the DNA-clamped state with one closed (A) and two open (B and C) conformations. Densities for ATP/ADP (magenta) and magnesium ion (yellow) are shown as transparent surfaces. (D) Structure superimposition of the human SMC5/6 complex with three conformations in the DNA-clamped state. SMC5 in the closed and open conformations is colored cyan, light cyan, and light gray, respectively. (E) Conformational change of SMC5 in the closed and open conformations. The coloring is the same as in panel D. Arrows indicate the motion during the transition from the closed to open conformation. (F) The signature motif of SMC5 and the Walker A motif of SMC6 contact ATP.

Importantly, ATP hydrolysis on the SMC6 side correlates with opening of the interface between the NSMCE1–NSMCE3 dimer and the SMC5 coiled coils, accompanied by rotation of the NSMCE1–NSMCE3 module. Superimposition of the DNA-clamped structures aligned on the SMC6 head revealed a subtle shift of the α6–α8 helices in the SMC5 head during the transition from closed to open conformations (Figures 4D and 4E). Both the SMC5 ABC signature motif, located at the N-terminal region of the α7 helix, and the SMC6 Walker A motif, which contacts the SMC5 α8 helix, directly engage ATP, including its γ-phosphate (Figure 4F). Accordingly, the conformations of the SMC5 α7 and α8 helices are likely coupled to the ATP- and ADP-bound states. Although γ-phosphate removal initially induces only a minor local shift in the SMC5 α7 and α8 helices, this perturbation can propagate through the interacting α6 helix to the coiled-coil arm, ultimately driving its dissociation from the NSMCE1–NSMCE3 dimer.

### Dynamic DNA clamping by the human SMC5/6 complex

In the DNA-clamped state, DNA is accommodated in a positively charged channel formed by engaged SMC5–SMC6 heads and the NSMCE1–NSMCE3 dimer (Figure S6A). DNA is primarily clamped by the SMC6 head and NSMCE3 in the closed conformation, supported by previous biochemical observations^54^. On one side, basic residues in the SMC6 head line up in the DNA-binding interface; on the other side, NSMCE3 interacts with DNA through its WHD-A and WHD-B (Figure 5A). These interactions are predominantly with the DNA phosphate backbone, consistent with the non-sequence-specific DNA binding mode of SMC5/6 complex. Mutating the key DNA-binding residues of NSMCE3 by charge reversal, including K107E/R108E and R229E, destroyed DNA-boosted ATP hydrolysis by the human SMC5/6 complex, supporting that they contribute to DNA binding and complex activation (Figures 5B and S1D).

**Figure 5.**
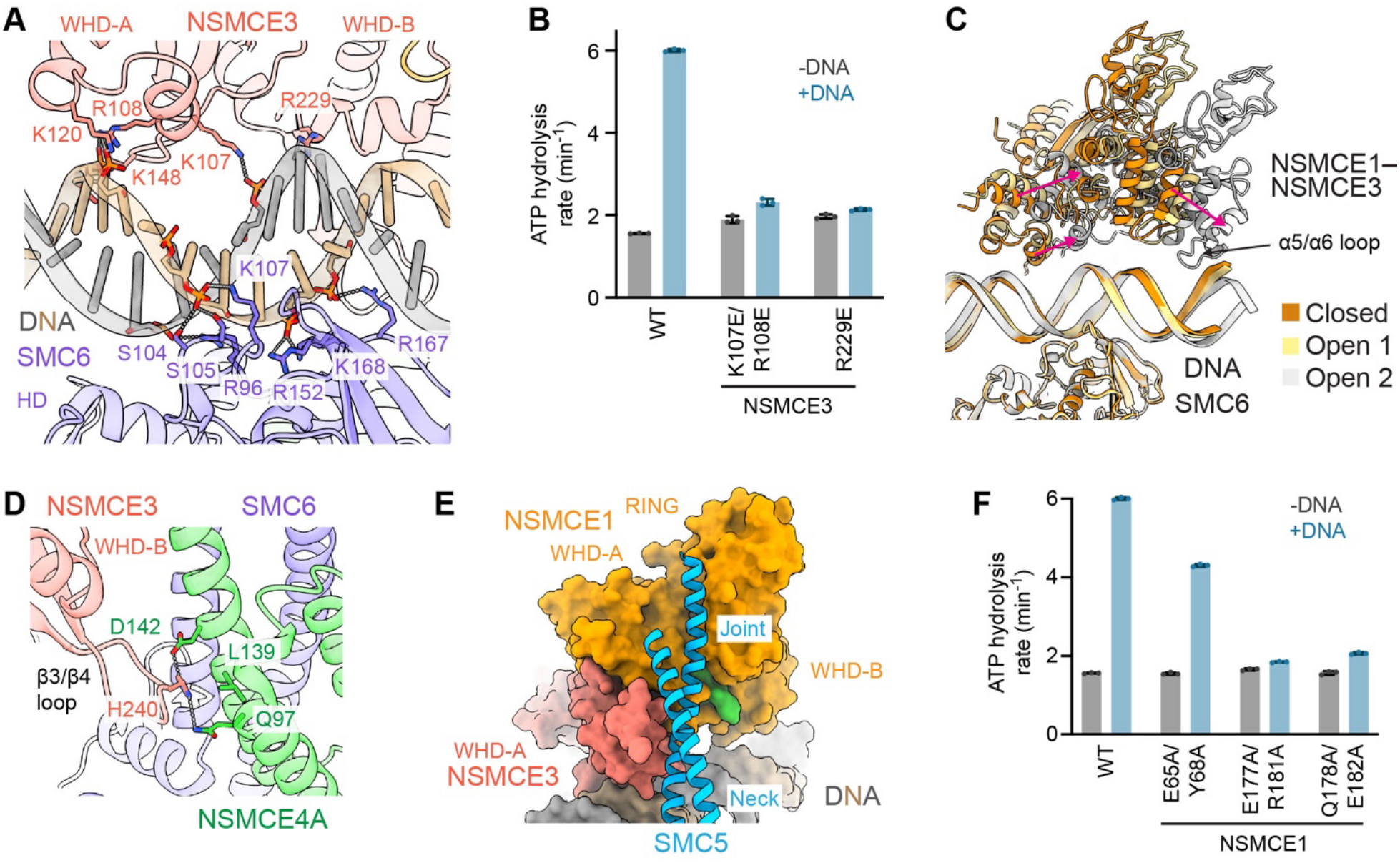
Interfaces of the human SMC5/6 complex in the DNA-clamped state. (A) DNA-binding interface of the human SMC5/6 complex in the DNA-clamped state with closed conformation. Interface residues are shown as sticks. (B) ATPase activities of wild-type and DNA-binding interface mutants of the human SMC5/6 complex were measured in the absence and presence of DNA. Data are represented as mean ± SD from independent measurements (n = 3). (C) Structure superimposition of the human SMC5/6 complex with three conformations in the DNA-clamped state. Structures in the closed and open conformations are colored colored orange, yellow, and light gray, respectively. Arrows indicate the motion of the NSMCE1–NSMCE3 dimer during the transition from the open to closed conformations. (D) Detailed view of the interface between the NSMCE3 β3/β4 loop and the NSMCE4A HTH domain in the DNA-clamped state. (E) The SMC5 joint binds to a surface formed by all three NSMCE1 domains. (F) ATPase activities of the human SMC5/6 complex carrying NSMCE1 interface mutations were measured in the absence and presence of DNA. Data are represented as mean ± SD from independent measurements (n = 3).

Human NSMCE1 WHD-B contains a positively charged segment between the α5 and α6 helices that interacts with SMC5 in the resting state, lies adjacent to the DNA in the closed conformation and open conformation 1, and forms direct contact with DNA in the open conformation 2 (Figures 1F and 5C). Conversely, NSMCE3 forms progressively fewer contacts across three conformations, exhibiting weakened DNA interactions in the intermediate open conformation 1 and even fewer contacts in open conformation 2 than in the closed conformation. This reciprocal handoff suggests that ATP hydrolysis on the SMC6 side shifts primary DNA contacts from NSMCE3 to NSMCE1, potentially facilitating DNA sliding. While most residues in the DNA-binding interface of SMC6 are conserved in humans and yeast, those in NSMCE3/NSE3 are largely not (Figures S4C and S4E). Furthermore, yeast NSE1 does not directly contact DNA in the reported structure of the yeast SMC5/6 complex (Figures S6B–S6D)^48^. Sequence alignment and structural comparison further showed that the DNA-contacting basic segment is present in human and mouse NSMCE1, as well as in *Drosophila* NSE1, but is absent in NSE1 from *Caenorhabditis elegans*, *Arabidopsis thaliana,* and yeast, where the corresponding loop is shorter in the reported structure (Figures S4B, S6C and S6D). This evolutionary divergence suggests that this basic region of NSMCE1 likely confers an additional layer of regulation during DNA transaction in higher eukaryotes.

### NSMCE subunits bridge SMC coiled-coil arms in the DNA-clamped state

In the DNA-clamped state, NSMCE3 primarily engages the NSMCE4A HTH domain on the SMC6 neck through its β3/β4 loop, with limited direct contact with SMC6 (Figure 5D). On the opposite side of the complex in the closed conformation, NSMCE3 WHD-A contacts the SMC5 neck, while NSMCE1 engages the SMC5 joint (Figure 5E). All three domains in NSMCE1 participate in SMC5 binding. NSMCE1 WHD-A and WHD-B, together with NSMCE3 WHD-A, contact the SMC5 coiled-coil arm via hydrogen bonding, cation–π, and electrostatic interactions (Figures S6E and S6F). Consistent with the conformational flexibility of the SMC5 joint, clear cryo-EM density is observed at the interface between the NSMCE1 RING domain and the SMC5 joint, yet its locally low resolution precludes precise modeling. In support of these structural observations, structure-guided NSMCE1 mutations E177A/R181A and Q178A/E182A in WHD-B designed to disrupt hydrogen bonds and salt bridges with SMC5 abrogated the DNA-stimulated ATPase activity of the SMC5/6 complex, whereas E65A/Y68A in WHD-A had a milder effect, suggesting NSMCE1 WHD-B is more critical for SMC5 binding in the DNA-clamping state (Figures 5F and S1D).

The cryo-EM map enables us to construct a more complete model of NSMCE4A. In addition to its C-terminal region interaction with the SMC5 head through the WHD, as observed in the yeast structure^47,48^, NSMCE4A contacts the SMC6 head via the adjacent linker (Figure S6G). The loop preceding the NSMCE4A WHD, spanning residues 244-264, meanders along the SMC6 head and further stabilizes and seals the engaged SMC5–SMC6 heads. This binding mode of NSMCE4A to the SMC6 head resembles that of the kleisin MukF to ν-MukB in the *Photorhabdus thracensis* MukBEF complex^55^, suggesting a conserved feature for KITE-type SMC complexes.

### Conformational transition of the human SMC5/6 complex upon ATP and DNA binding

Comparison of the SMC5/6 complex in three major states—resting, primed, and DNA-clamped states—revealed extensive remodeling of inter-subunit interactions (Figure 6). In the resting state, the NSMCE1 side of the NSMCE1–NSMCE3 dimer contacts the SMC5 head, while SMC6 is flexibly linked to NSMCE3 by NSMCE4A (Figure 6A, top). In contrast, in the primed state, the NSMCE3 part of this dimer directly contacts SMC6, whereas SMC5 is not stably engaged and instead dynamically swings around the rigid part (Figure 2). In particular, we resolved conformation 1 with a subset of particles, in which the SMC5 head positions close to the SMC6 head, suggesting transient head juxtaposition (Figure 6A, middle). These observations indicate that the NSMCE4A-tethered NSMCE1–NSMCE3 heterodimer alternates between interaction modes, preferentially contacting either SMC5 or SMC6. Transition between the resting and primed states involves pronounced rearrangements in SMC5, SMC6, and the NSMCE1–NSMCE3 dimer (Figure 6B; Movie S4). Although the DNA-binding surface of NSMCE1–NSMCE3 is exposed in the resting state, DNA binding to this surface would cause a steric clash with the SMC5 neck (Figure 6C). With reference to the SMC6 neck and the attached NSMCE4A HTH domain, the SMC6 head and the NSMCE1–NSMCE3 dimer rotate outward to adopt the primed state, in which conformational dynamics allow DNA to contact both and poise the complex for DNA capture (Figure 6B; Movie S4). Concomitantly, SMC5 undergoes rotation, either disengaging from NSMCE1 (conformation 1) or changing the binding mode (conformation 2). In conformation 1 of the primed state with juxtaposed SMC5–SMC6 heads, SMC5 still hinders DNA binding to the complex (Figure 6D); therefore, its dissociation from the SMC6 head and formation of the bridged conformation 2 are required for DNA access. Specific mutations that disrupt either the resting or primed state eliminate DNA-stimulated ATPase activity of the SMC5/6 complex, supporting a model in which rewiring inter-subunit contacts is essential for DNA-dependent activation of the SMC5/6 complex. DNA binding to the NSMCE1–NSMCE3 dimer likely introduces a steric clash with SMC5, disrupting the resting state or primed conformation 1 and driving rotation of the dimer and SMC5. ATP binding also likely contributes to these conformational transitions, potentially by promoting SMC head rotation, as reported for isolated SMC proteins from cohesin and condensin^52,56^. Alternatively, the SMC5/6 complex may dynamically sample between resting and primed states, while ATP and DNA binding facilitate the conformational transition.

**Figure 6.**
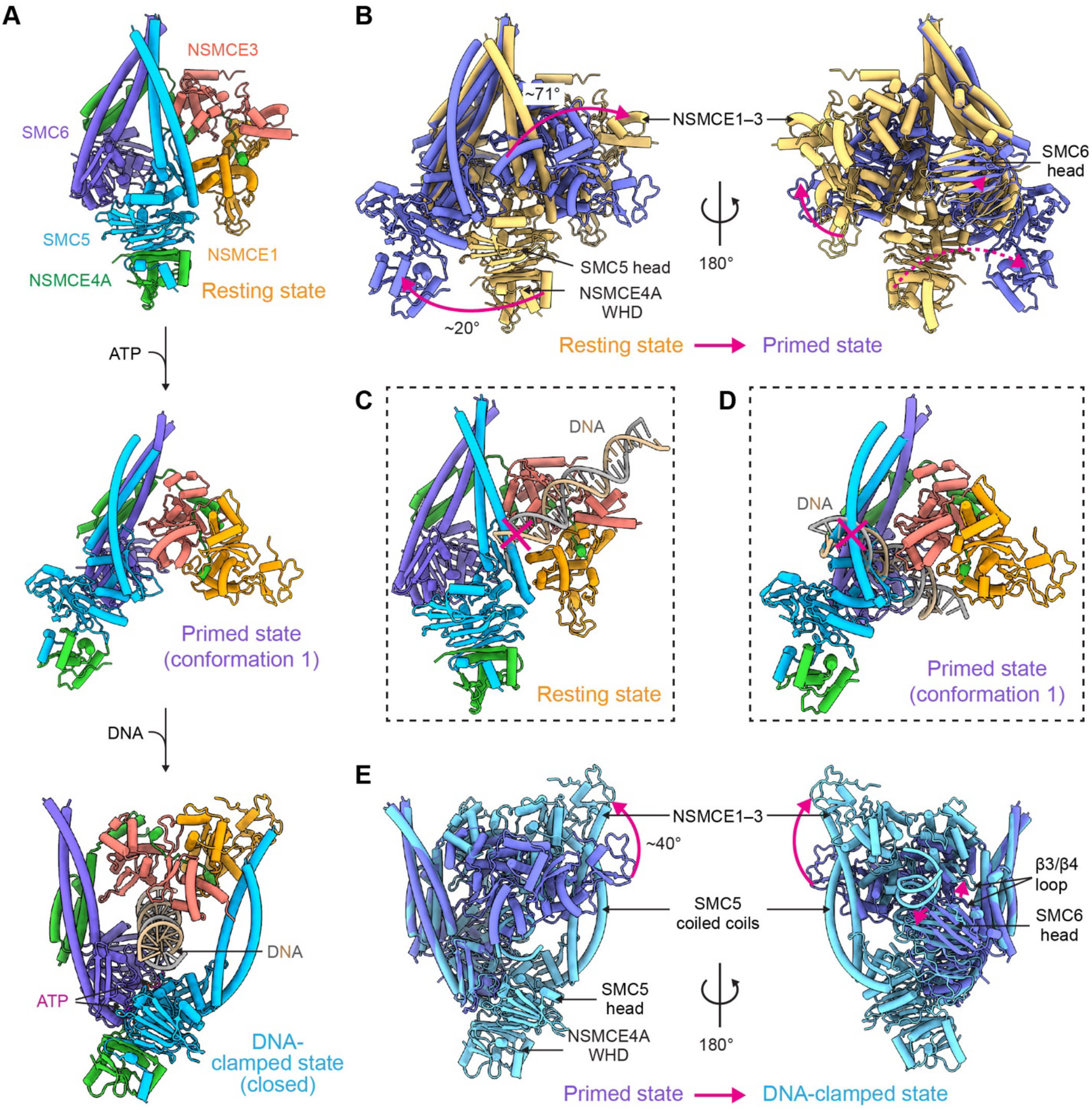
Conformational transitions of the human SMC5/6 complex. (A) Structural comparison of the human SMC5/6 complex in resting (top), primed (middle), and DNA-clamped (bottom) states. The transition from the resting to the primed state is likely coupled to ATP binding. ATP and DNA binding drive the conversion of the complex from the primed to DNA-clamped state. (B) Conformational changes accompanying the transition of the SMC5/6 complex from the resting (yellow) to primed (slate) state. (C and D) Models of DNA binding to the NSMCE1–NSMCE3 dimer in the resting state (C) and the primed state conformation 1 (D), where DNA clashes with SMC5 neck. (E) Conformational changes accompanying the transition of the SMC5/6 complex from the primed (slate) to DNA-clamped (cyan) state. SMC6 head rotates and the NSMCE3 β3/β4 loop shifts upwards when the SMC5/6 complex transitions from the primed to DNA-clamped state.

In the DNA-clamped state, NSMCE3 forms a stable interaction with the SMC6 neck and NSMCE4A HTH domain, whereas the contact between the NSMCE1–NSMCE3 dimer and the SMC5 joint remains dynamic (Figure 3). The overall binding mode of the NSMCE1–NSMCE3 dimer, specifically the NSMCE3 subunit, to the SMC6 neck region shows similarities between the primed and DNA-clamped states, suggesting that the primed state is likely a DNA-clamping intermediate (Figure 6E). Upon DNA clamping, both the SMC6 head and the NSMCE1–NSMCE3 dimer rotate inward, accompanied by an upward shift of the NSMCE1–NSMCE3 dimer along the SMC6 neck (Figure 6E and Movie S5). This state transition remodels the interfaces between NSMCE3 and the SMC6–NSMCE4A module. The primary NSMCE3-binding surface shifts from the SMC6 neck in the primed state to the NSMCE4A HTH domain in the DNA-clamped state. This change enables the NSMCE1–NSMCE3 dimer to simultaneously contact both SMC arms. Concurrently, the inward rotation of the SMC6 head facilitates ATP-mediated engagement of the SMC5 head and accommodates DNA within the central chamber, thereby activating the complex. Without separating the two SMC heads, i.e., in the resting state and primed conformation 1, or without opening the gate between SMC6 neck and NSMCE4A, DNA cannot enter the central chamber to assemble the DNA-clamped state.

### Interface mutations in the human SMC5/6 complex compromise chromosome stability

Depletion of SMC5/6 subunits causes defects in mitotic chromosome segregation in mammalian cells^57,58^. To evaluate the physiological importance of the state-specific interfaces identified in our structures, we generated HeLa cell lines with Tet-on inducible expression of wild-type or mutant NSMCE1 and NSMCE3. We knocked down endogenous NSMCE1 or NSMCE3 in HeLa cells using RNA interference and assessed functional rescue by the wild-type proteins or representative state-specific mutants. shRNA-mediated knockdown of NSMCE1 or NSMCE3 markedly reduced their respective protein levels and induced the formation of mitotic chromosome bridges or lagging chromosomes (Figures 7A–7D). Doxycycline-induced expression of wild-type NSMCE1 or NSMCE3 largely rescued chromosome segregation defects in these cells. However, neither the NSMCE1 resting-state interface mutant S126A/T127A nor the DNA-clamping-state interface mutants E177A/R181A and Q178A/E182A efficiently reduced the proportion of NSMCE1-knockdown cells exhibiting chromosome bridges or lagging chromosomes (Figure 7B). Similarly, neither the NSMCE3 primed-state interface mutant R236D/R237D nor the DNA-clamped-state interface mutants K107E/K108E and R229E rescued chromosome segregation defects in NSMCE3-knockdown cells to the level achieved by wild-type NSMCE3 (Figure 7D). Furthermore, the NSMCE1 mutant K140E/K142E, expected to weaken interactions in both the resting and DNA-clamped states, and the NSMCE3 mutant P239D/H240D, expected to affect interfaces in both the primed and DNA-clamped states, also failed to efficiently rescue chromosome segregation defects in NSMCE1- or NSMCE3-knockdown cells, respectively (Figures 7B and 7D). Together, these results demonstrate that the interactions of NSMCE1 and NSMCE3 with SMC5–SMC6 and DNA across the resting, primed, and DNA-clamped states are critical for maintaining chromosome stability.

**Figure 7.**
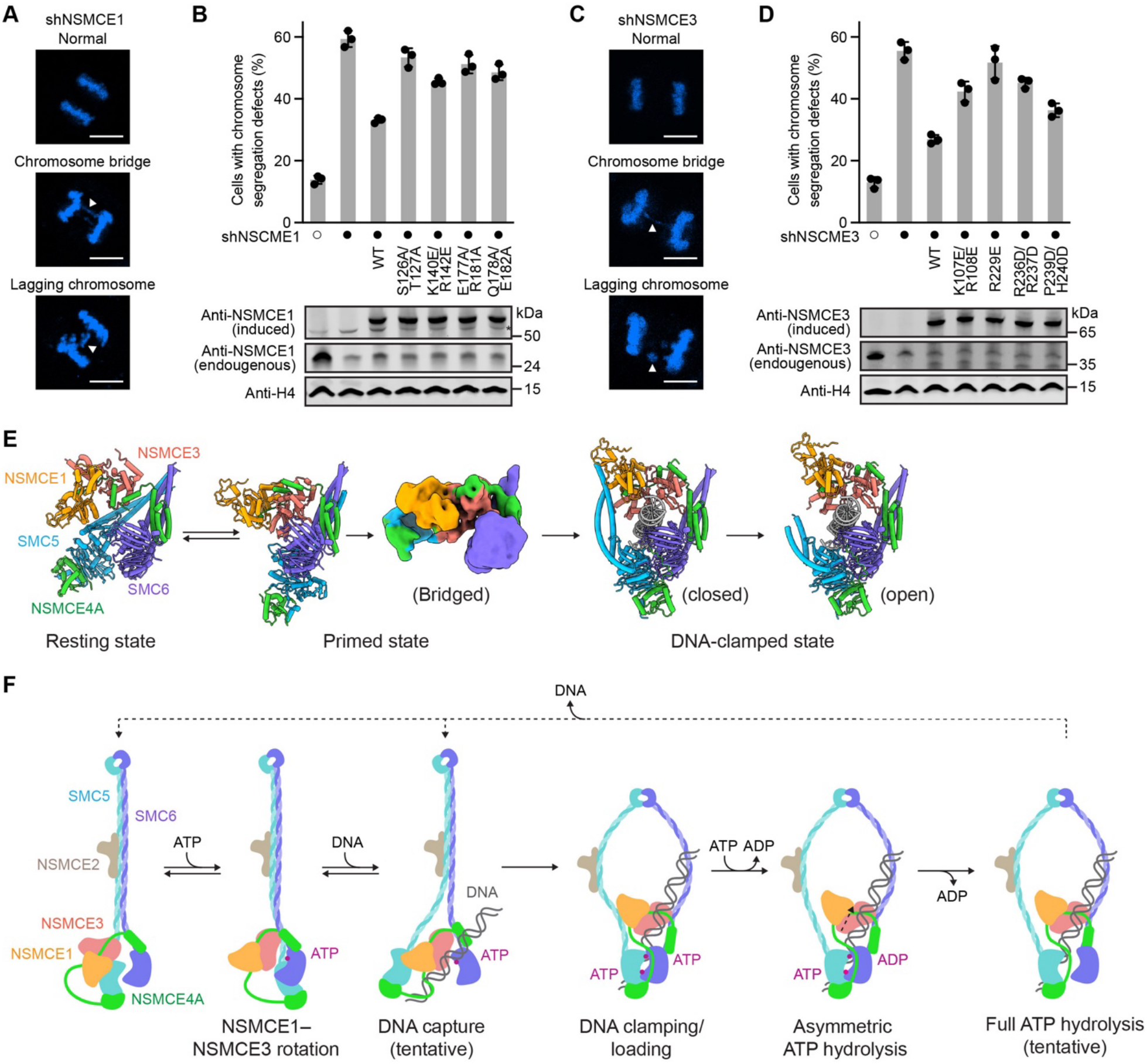
Interface mutations of the human SMC5/6 complex compromise chromosome segregation. (A) Representative images showing chromosome bridges and lagging chromosomes upon NSMCE1 depletion. Scale bar: 10 μm. Asterisk indicates nonspecific bands. (B) Percentage of cells with chromosome segregation defects (chromosome bridges and lagging chromosomes) upon NSMCE1 depletion and rescue with wild-type or mutant NSMCE1. Immunoblots show the expression levels of NSMCE1 and SMC6. Data are represented as mean ± SD from independent experiments (n = 3). (C) Representative images showing chromosome bridges and lagging chromosomes upon NSMCE3 depletion. Scale bar: 10 μm. (D) Percentage of cells with chromosome segregation defects (chromosome bridges and lagging chromosomes) upon NSMCE3 depletion and rescue with wild-type or mutant NSMCE3. Immunoblots show the expression levels of NSMCE3 and SMC6. Data are represented as mean ± SD from independent experiments (n = 3). (E) Structures of the human SMC5/6 complex determined in this study. (F) A model for DNA loading by SMC5/6 complex. Upon ATP binding, SMC5/6 complex transitions from the resting to primed state, priming the complex for DNA capture in the bridged state. A DNA segment is clamped in the lower compartment formed by the SMC6 and NSMCE subunits. Asymmetric ATP hydrolysis at the SMC6 head side leads to the opening of the gate between the SMC5 coiled-coil arm and the NSMCE1–NSMCE3 dimer, allowing DNA sliding in the central chamber. Subsequent full hydrolysis of two ATPs disengages the SMC heads, releasing the captured DNA segment. In the meantime, realignment of the SMC coiled-coil arms returns the complex to the basal state for capture of the next DNA segment. The structures corresponding to the first five conformations are shown in (E).

## DISCUSSION

SMC5/6 complex is an ATP-driven machinery that functions during DNA replication and repair to maintain genome stability. Our cryo-EM structures of the human SMC5/6 complex across multiple conformational states, together with previously reported structures of the yeast complex^47,48^, provide mechanistic insights into its DNA loading and activation. Transitions among the resting, primed, and DNA-clamped states require coordinated, large-scale rearrangements of SMC heads, coiled-coil arms, and NSMCE subunits to assemble a central DNA-clamping chamber (Figures 7E and 7F). Specifically, the complex likely undergoes profound resting-to-primed structural rewiring to enable initial DNA capture; subsequent ATP-driven engagement of SMC heads completely encloses the DNA within a chamber formed by the engaged heads and NSMCE4A-tethered NSMCE1–NSMCE3 dimer, establishing the DNA-clamped state, which promotes ATP hydrolysis. The human SMC5/6 complex retains substantial conformational dynamics, even in the DNA-clamped state. This inherent structural plasticity likely enables the complex to accommodate the diverse DNA intermediates encountered during DNA replication and repair^59–61^.

Asymmetric ATP binding and hydrolysis across two SMC ATPase heads are functionally critical for cohesin, condensin, and SMC5/6 complex. The SMC1 signature motif is important for DNA entrapment and release of cohesin, and the SMC2 signature motif is critical for loop extrusion activity of condensin^62–64^. ATP sequentially binds to yeast Smc4 and Smc2 heads in condensin, releasing Ycs4 from the Smc4 head and Brn1 from the Smc2 head, respectively^52^. Mutation in the arginine finger of Smc6 had a more severe effect than the Smc5 mutation on chromatin association of the SMC5/6 complex in fission yeast^65^. Here, we captured the human SMC5/6 complex in an asymmetric nucleotide-bound, DNA-clamped state (Figure 4). By resolving different conformations in this DNA-clamped state, we further revealed that ATP hydrolysis on the SMC6 side is coupled to opening of the SMC5–NSMCE1/3 interface, which likely facilitates DNA sliding within the central chamber of the complex (Figure 7F). This model is supported by the differential DNA-binding modes of the NSMCE1–NSMCE3 dimer in three nucleotide-bound conformations (Figure 5C). Subsequent hydrolysis of both ATP molecules drives SMC5–SMC6 head disengagement, loosening the captured DNA. DNA is either released from the head following the complex return to the bridged state or retained between the NSMCE1–NSMCE3 dimer and the disengaged SMC6 head. ATP rebinding then resets the machinery to the DNA-clamped state, thereby capturing a new DNA segment. This mechanochemical cycle provides a structural basis for processive translocation of the complex along DNA. When coupled through dimerization, as in bacterial SMC complexes but not yet observed in SMC5/6 complex, this reaction cycle could drive symmetric DNA loop extrusion^44^. Alternatively, complete ATP hydrolysis may unlock the SMC6–NSMCE4A gate on the other side, allowing topological DNA entrapment (Figure S7A), an activity observed in the yeast complex^43,45^. Subsequent realignment of the SMC5–SMC6 coiled-coil arms would return the complex toward the resting state, ultimately trapping DNA within the subcompartment formed by the NSMCE4A-tethered SMC5 head and NSMCE1–NSMCE3 dimer.

Both eukaryotic SMC5/6 and bacterial SMC complexes belong to the KITE-type SMC family, yet they differ in subunit composition and conformational regulation. Bacterial SMC complexes typically comprise SMC and KITE homodimers paired with a kleisin subunit that, in systems such as MukBEF and Wadjet (JetABC), dimerizes to assemble a dimeric SMC holocomplex. Recent structural studies of MukBEF and Wadjet indicate that they initially engage DNA in a capture or boarding state before transitioning to a loaded state, a switch coupled to ATP hydrolysis and KITE rotation^55,66–70^ (Figures S7B and S7C). In SMC5/6 complex, rotation of the KITE heterodimer into the primed state exposes its DNA-binding interface, functionally paralleling the bacterial capture/boarding states to facilitate initial DNA engagement (Figure 7F). However, this initial DNA capture by SMC5/6 complex also relies on NSMCE1–NSMCE3-mediated separation and bridging of two SMC heads, a feature not yet observed in JetABC or MukBEF but structurally analogous to the head-bridged conformation of yeast condensin, albeit without large-scale HAWK rotation when compared to the apo/non-engaged state^71^ (Figure S7D), suggesting that KITE- or HAWK-mediated head bridging is a conserved architecture among eukaryotic SMC complexes.

Upon head engagement, the DNA-binding mode of SMC5/6 complex in the clamped state resembles that of the bacterial complexes in the DNA-loaded state^68^, as DNA is enclosed within a chamber formed by SMC, KITE, and kleisin subunits. Despite this similarity, their underlying loading mechanisms diverge in two fundamental respects. First, in the ATP-bound capture/boarding states of JetABC and MukBEF, the kleisin dissociates from the ν-SMC neck regardless of DNA presence, opening the entry gate so that subsequent ATP hydrolysis drives topological DNA loading^67,68^. By contrast, the ν-SMC neck–kleisin gate of SMC5/6 remains closed in the presence of ATP, allowing DNA clamping to proceed without ATP hydrolysis. ν-SMC neck opening driven by ATP-binding has only been observed in the trimeric subcomplex of cohesin, yet not in intact eukaryotic SMC complexes^72^. Second, although the SMC–kleisin ring is sealed in both structures, DNA is topologically entrapped inside the ring in the loaded state of JetABC, whereas it is non-topologically clamped in SMC5/6 complex. This structural distinction aligns with functional studies demonstrating that loop-extruding JetABC topologically entraps DNA to sense plasmid circularity, whereas topological entrapment is dispensable for DNA loop extrusion by SMC5/6 complex^44,66^. More broadly, a head-engaged DNA-clamped state has been observed in eukaryotic cohesin and condensin, as well as in MukBEF where it was proposed to represent an unloading intermediate^48,53,55,73–77^. These mechanistic parallels and divergences show that SMC5/6 complex integrates hallmark features of both bacterial KITE-type and eukaryotic HAWK-type SMC complexes, positioning it as an evolutionary intermediate between the two families.

Together, this work establishes a structural framework for how coordinated subunit rearrangements and asymmetric ATP hydrolysis orchestrate DNA loading and activation of SMC5/6 complex, which is essential for chromosome stability maintenance. These structural and mechanistic insights provide a blueprint for future biophysical studies, functional characterization, and theoretical simulations aimed at dissecting how SMC5/6 complex couples ATP-driven conformational dynamics to DNA entrapment and loop extrusion to safeguard genome stability. It also provides a structural basis for studying genome instability disorders. For example, the mutation SMC5 H990D identified in individuals with Atelís syndrome would impair ATP binding, while the mutation NSMCE3 L264F, which was identified in patients with severe lung disease immunodeficiency and chromosome breakage syndrome, would affect protein folding^19,20^ (Figures S6H and S6I). Following the initial submission of this manuscript for peer review, a preprint by Wong *et al*. reported that the bridged state is also present in the budding yeast SMC5/6 complex^78^. Together with reported structures of the yeast complex^47,48^, these findings indicate that yeast and mammalian SMC5/6 complexes undergo conserved conformational transitions during DNA loading and activation, although species-specific regulatory differences may exist.

### Limitations

A limitation of this study is that we could not directly visualize DNA in the transient intermediates of initial engagement and medial capture, likely owing to their intrinsic conformational flexibility. Resolving DNA-bound conformations of SMC5/6 complex in these additional states, as recently achieved for bacterial KITE-type SMC complexes^66–68^, will be essential to directly validate the complete capture-to-loading trajectory and define its physiological relevance.

## ACKNOWLEDGEMENTS

We thank Dr. Hongtao Yu for manuscript review and insightful suggestions and Dr. Lei Wei for kindly sharing the original plasmids of human SMC5/6 complex components. We thank the staff at the Cryo-EM and Microscopy Facilities of Westlake University for technical assistance. This work was supported by the National Natural Science Foundation of China (32271264 to Z.S.), the High-level Talents Special Support Program of Zhejiang Province (2023R5245 to Z.S.), the Special Fund of the State Key Laboratory of Gene Expression (SKLGE-ZX-2025007 to Z.S.), the National Science and Technology Major Project (2026ZD01912700 to Z.S.), the Zhejiang Key Laboratories Project (2024E10052 to Z.S.), the “Pioneer” and “Leading Goose” R&D Program of Zhejiang Province (2024SSYS0033 to Z.S.) and the Westlake Education Foundation (to Z.S.).

## AUTHOR CONTRIBUTIONS

Z.S. supervised the study. J.L. performed protein purification, biochemical experiments, cryo-EM experiments, and data analysis. W.H. contributed cellular experiments and data analysis. J.Y. and Y.S. contributed to protein purification. Z.S. performed cryo-EM data processing, model building, and data analysis. Z.S. wrote the manuscript with input from all co-authors.

## METHODS

### Cell lines and antibodies

Sf9 cells were cultured in Gibco™ Sf-900™ II SFM serum-free medium (Thermo Fisher Scientific, #10902104), and High Five cells were cultured in SIM HF medium (Sino Biological, #MHF1). Sf9 and High Five cells were maintained in a shaking incubator at 27°C, 130 rpm. HEK293T and HeLa cells were cultured in Dulbecco’s Modified Eagle Medium (DMEM) and maintained at 37°C in a humidified atmosphere containing 5% CO_2_.

The following primary antibodies were used for immunoblotting: anti-NSMCE1 rabbit (Proteintech, #32113-1-AP), anti-NSMCE3 rabbit (Proteintech, #32113-1-AP), and anti-H4 rabbit (Abclonal, #A19815). The following secondary antibodies were used for immunoblotting: anti-mouse IgG (H+L) (DyLight 680 Conjugate)(Cell Signaling Technology, #5470S) and anti-rabbit IgG (H+L) (DyLight 800 4X PEG Conjugate) Cell Signaling Technology, #5151S).

### Protein expression and purification

The original plasmids of human SMC5, SMC6, NSMCE1, NSMCE2, NSMCE3 and NSMCE4A were kindly gifted by Dr. Lei Wei at Westlake University. These genes were cloned into pFastBac-based vectors, with a C-terminal TwinStrepII tag on SMC5 and an N-terminal His tag on NSMCE1. SMC5 together with SMC6, and NSMCE1 together with NSMCE2, NSMCE3 and NSMCE4A were further subcloned into pBIG1a vector^79^. For the SMC5/6 complex with NSMCE1 or NSMCE3 mutation, NSMCE2 and NSMCE4A together with either NSMCE3 or NSMCE1 were subcloned into pBIG1a vector, respectively. All mutants were constructed by overlapping PCR followed by DpnI digestion. Walker B motif mutations (SMC5 E1020Q and SMC6 E1016Q) were generated to produce an ATPase-deficient mutant (SMC5/6^EQ^). Six subunits of the wild-type human SMC5/6 complex and its mutants were co-expressed in High Five cells using the Bac-to-Bac Baculovirus Expression System (Thermo Fisher Scientific).

High Five cells expressing human SMC5/6 complex were resuspended in Lysis Buffer HN300MG (20 mM HEPES-NaOH, pH 8.0, 300 mM NaCl, 2 mM MgCl_2_, 10% glycerol, 5 mM 2-mercaptoethanol) supplemented with 1 mM PMSF, 0.15 µM aprotinin, 10 µM bestatin, 1.4 µM E-64, 1 µM leupeptin, 1 µM pepstatin, 50 U/mL recombinant Serratia marcescens nuclease (Abclonal), and 0.05% IGEPAL CA-630, and then disrupted by a sonicator (Xiaomei Chaosheng). The cell lysate was cleared by centrifugation at 22554 × *g* for 1 h at 4°C. The supernatant was mixed with STarm Streptactin Beads 4FF (Smart-Lifesciences) for 1 h at 4°C and then applied to a gravity column. The resin was washed with Lysis Buffer HN300MG supplemented with 0.02% IGEPAL CA-630 and eluted with Lysis Buffer HN300MG supplemented with 0.02% IGEPAL CA-630 and 50 mM biotin. The eluate was mixed with Ni-NTA Beads (Smart-Lifesciences) for 1 h at 4°C and then applied to a gravity column. The resin was washed with Lysis Buffer HN300MG supplemented with 0.02% IGEPAL CA-630 and 20-50 mM imidazole. The bound protein samples were eluted with Lysis Buffer HN300MG supplemented with 0.02% IGEPAL CA-630 and 300 mM imidazole. The sample was further purified on a Superose™ 6 Increase 10/300 GL column (Cytiva) pre-equilibrated with GF Buffer HK200MG (20 mM HEPES-NaOH pH 8.0, 200 mM KCl, 2 mM MgCl_2_, and 0.5 mM TCEP). Samples were detected by SDS-polyacrylamide gel electrophoresis (SDS–PAGE) and Coomassie blue staining. The fractions containing pure samples were collected and concentrated with a Pierce™ Protein Concentrator PES, 100K MWCO (Thermo Fisher Scientific). Freshly purified samples were used for cryo-EM study. For biochemical experiments, samples were snap frozen in liquid nitrogen and stored at −80°C.

### DNA substrates

The following DNA oligos were synthesized in Genscript Biotech for biochemical and structural experiments:

DNA40-s: 5’-TTTTGAAAAGCAAGCATAAAAGATCTAAACATAAAATCTG-3’

DNA40-a: 5’-CAGATTTTATGTTTAGATCTTTTATGCTTGCTTTTCAAAA-3’

DNA60-s: 5’-TGGTTTTTATATGTTTTGTTATGTATTGTTTATTTTCCCTTTAATTTTAGGATATGAAAA-3’

DNA60-a: 5’-TTTTCATATCCTAAAATTAAAGGGAAAATAAACAATACATAACAAAACATATAAAAACCA-3’

DNA80-s: 5’-CGCAATCCAAGGCTAACCACCGTGCATCGATGTTGAAAGAGGCCCTCCGTCCTTATTACTTCAAGTCCCTGGGGTGCAGG-3’

DNA80-a: 5’-CCTGCACCCCAGGGACTTGAAGTAATAAGGACGGAGGGCCTCTTTCAACATCGATGCACGGTGGTTAGCCTTGGATTGCG-3’

These oligos were dissolved in 30 mM HEPES-NaOH, pH 7.5, 100 mM KCl. Complementary oligos were mixed at equal molar ratios, heated to 95°C for 5 min, and then slowly cooled to room temperature. For ATPase assay and cryo-EM sample preparation, DNA40/60/80-s and DNA40/60/80-a were annealed to produce dsDNA with different length. The annealed DNA duplexes were aliquoted and frozen at −20°C.

### ATPase assay

The ATPase activity was assayed with the Malachite Green Phosphate Assay Kit (Sigma-Aldrich). Typically, a reaction system contains 0.2 μM each protein and 0.2 mM ATP in 20 μL of the ATPase Buffer (20 mM HEPES-NaOH pH 8.0, 75 mM KCl, 2 mM MgCl_2_, 1 mM DTT, 0.1 mg/ml BSA, 5% glycerol) in the absence or presence of 0.2 μM 60 bp dsDNA and was incubated at 30°C for 30 min. 5 μL of Working Reagent was added to the reaction sample, and incubated at room temperature for 30 min. Then, 20 μL of the reaction mixture was transferred to an Opaque 384-well Microplate (Revvity). Absorption at OD_620_ was measured with a Spark multimode microplate reader (TECAN). The concentration of free orthophosphate was detected, and the activity of ATPase was calculated with a standard curve. Three replicates were performed in one experiment, and each experiment was performed at least twice independently and obtained similar results. The data were analyzed with Prism 11 (GraphPad).

### Construction of stable cell lines

shRNA-resistant NSMCE1, NSMCE3, and their mutants were cloned into the pINDUCER20 vector (a gift from Dr. Zhejian Ji) with mScarlet3–HA dual tag. Each plasmid and the packaging plasmids (pMD2.G and psPAX2) were co-transfected into HEK293T cells with PEI MAX (Polysciences). Virus-containing supernatant was collected 72 h post-transfection and stored at -80°C. HeLa cells were infected with viral supernatants in the presence of 8 μg/mL Hieff Trans^®^Polybrene (YEASEN, #40804ES76), and stable pools were selected using 0.8-1 mg/mL G418 (MedChemExpress, #HY-17561) and maintained with 0.4 mg/mL G418. Gene expression was induced by the addition of 1 μg/ml doxycycline (MedChemExpress, #HY-N0565) in western blotting and fluorescence microscopy experiments.

### RNA interference, western blotting and fluorescence microscopy

shRNAs targeting NSMCE1 (5’-GGGAGTCTGGTGTCTTGAAAT-3’) or NSMCE3 (5’-CAGAAGAAGATTCCGATCAAG-3’) were cloned into pLKO.1 puro (a gift from Dr. Zixu Liu). Each plasmid, together with packaging plasmids (pMD2.G and psPAX2), was co-transfected into HEK293T cells. Virus-containing supernatant was collected 72 h post-transfection and stored at -80°C. HeLa cells were infected with viral supernatants in the presence of 8 μg/mL Hieff Trans^®^Polybrene and selected with 2 μg/mL puromycin (MedChemExpress, #HY-B1743A) at 24 h post-infection. Cells were collected after 72 h post-infection, counted, and denatured in SDS-Loading Buffer. RNA interference efficiency of endogenous NSMCE1 and NSMCE3 and induced protein expression levels were evaluated by western blotting using the indicated antibodies. Membranes were scanned with Odyssey DLx Imaging System (LI-COR).

HeLa cells with Tet-On inducible expression of NSMCE1 or NSMCE3 were cultured in 12-well plates. Cells were infected with shNSMCE3 or shNSMCE1 viral supernatants, and gene expression was induced by the addition of 1 μg/ml doxycycline one day post-seeding. Cells were selected with puromycin at 24 h post-infection, synchronized to the G2 phase with 9 μM Ro-3306 (MedChemExpress, HY-12529) at 54 h post-infection for 18 h, and then released into normal medium for 1 h. HeLa cells were fixed in 4% paraformaldehyde in phosphate-buffered saline (PBS) for 15 min at room temperature. DNA in fixed HeLa cells were stained with Hoechst 33342 MedChemExpress, #HY-15559A), followed by mounting with anti-fade medium (Beyotime, #P0126). Cells were imaged using a Zeiss LSM 980 microscope equipped with a Plan Apochromat 40× objective (NA 0.95). Normal cells and cells with chromatin bridges and lagging chromosomes were counted, with at least 100 cells per condition. Each experiment was performed at least three times independently.

### Cryo-EM sample preparation

The purified SMC5/6 complex was incubated with 1 mM ATP without or with 80 bp dsDNA in the Buffer HK75MG (20 mM HEPES-NaOH pH8.0, 75 mM KCl, 2 mM MgCl_2_, 0.5 mM TCEP) for 20 min at 30°C. Protein and DNA were used at an equal molar ratio. Then, n-octyl-β-D-glucoside was added to the samples with a final concentration of 0.05%. After centrifugation, 3.5 μL of 0.4 mg/mL of the sample with ATP only was applied onto glow-discharged holey carbon grids (QUANTIFOIL® Carbon R 1.2/1.3 on Gold 300, Quantifoil Micro Tools) or 3.5 μL of the sample in the presence of both ATP and DNA with a protein concentration of 0.075 mg/mL was applied to carbon grids with ultra-thin carbon layer (QUANTIFOIL® Carbon R 1.2/1.3 + 2nm Carbon on Copper 300, Quantifoil Micro Tools) with a blot force of -3 and a blot time of 3-3.5 s.

To prepare the DNA-bound human SMC5/6 complex, the purified SMC5/6^EQ^ complex was incubated with an equal molar quantity of 40 bp DNA and 1 mM ATP in the Buffer HK75MG for 20 min at 30°C. Then, n-octyl-β-D-glucoside was added to the samples with a final concentration of 0.05%. After centrifugation, 3.5 μL of the sample with a protein concentration of 0.4 mg/mL was applied onto glow-discharged holey carbon grids (QUANTIFOIL® Carbon R 1.2/1.3 on Gold 400, Quantifoil Micro Tools) with a blot force of 5 and a blot time of 2.5 s.

All cryo-EM grids were blotted for 4.5 s at 100% humidity using a Vitrobot Mark IV System (Thermo Fisher Scientific) before plunging into liquid ethane. The grids were screened on a Glacios Cryo-TEM (Thermo Fisher Scientific).

### Cryo-EM data collection and processing

A total of 12,464 movie stacks were collected for the samples of human SMC5/6 complex with ATP without or with DNA on Titan Krios G4 Cryo-TEM (Thermo Fisher Scientific) operating at 300 kV equipped with a Falcon 4i Direct Electron Detector and Selectris X Imaging Filter at a nominal magnification of 105,000 × (corresponding to 1.2 Å/pixel) and an accumulated dose of 50 e^−^/Å^2^. Patch motion correction, patch CTF estimation and the following processing steps were performed in CryoSPARC^80^. Micrographs with better than 10 Å resolution and relative ice thickness ranging from 1 to 1.1 were selected for particle picking. Generally, particles were initially picked up with Topaz^81^ using a pretrained ResNet16 model and then extracted at 320 pixels. Particles were subjected to 2D classification with 50 classes. 2D class averages representing projections in different orientations selected from the second round of 2D classification were used as templates for Topaz model training. The generated Topaz model was then used to pick particles across the entire dataset. Particles were extracted at 320 pixels and sorted by 2D classification. Particles with clear structural features were selected to generate initial maps. After several cycles of *ab initio* reconstruction (6 classes) and heterogeneous refinement for all picked particles, particles from the best classes of heterogeneous refinement were applied to non-uniform refinement. 3D variability was performed on refined particles in each state to analyze conformational heterogeneity. For the resting state, the SMC5–NSEMCE1/3/4A subcomplex was masked, applied to local refinement, and then combined with the SMC6–NSMCE4A part to generate a composite map. For the primed state, the SMC6–NSMCE4A and NSEMCE1/3/4A subcomplexes were masked, applied to local refinement, and then combined to generate a composite map. Refined local maps were further used for sharpening, local resolution estimation, and post-processing with DeepEMhancer^82^. To separate distinct conformations of the SMC5/6 complex in the primed state, masked 3D classification on SMC5–NSEMCE4A was performed, and two different conformations (primed 1 and 2) were obtained. Representative 2D class averages, 3D maps, and sample densities of each complex are shown in Figure S2.

A total of 7540 movie stacks were collected for the sample of SMC5/6^EQ^ complex in the presence of ATP and DNA on Titan Krios G4 Cryo-TEM operating at 300 kV equipped with a Falcon 4i Direct Electron Detector and Selectris X Imaging Filter at a nominal magnification of 130,000 × (corresponding to 0.92 Å/pixel) and an accumulated dose of 50 e^−^/Å^2^. Patch motion correction, patch CTF estimation, particle picking and extraction, and 2D classification were performed as above. Particles with clear structural features in 2D classification were selected to generate three initial maps. After several cycles of *ab initio* reconstruction, heterogeneous refinement for all picked particles, and 3D classification on selected particles, three maps with different conformations were subjected to non-uniform refinement. To improve the local resolution of each map, the SMC5/6–NSMCE4A–DNA and NSMCE1/3/4A parts were masked separately, applied to local refinement, and then combined to generate a composite map. Refined local maps were further used for sharpening, local resolution estimation, and post-processing with DeepEMhancer. 3D variability was performed on all refined particles to analyze conformational heterogeneity. Representative 2D class averages, 3D maps, and sample densities of each complex are shown in Figure S5.

### Model building and refinement

Initial models of each subunit of the human SMC5/6 complex were obtained from AlphaFold Protein Structure Database^83,84^. Predicted models were split by structural domains and docked into sharpened cryo-EM maps of human SMC5/6 complexes in UCSF ChimeraX^85^. Generated initial structural models were iteratively built manually in Coot^86^ and refined with real-space refinement in Phenix^87,88^. The refined subcomplex models were docked to other cryo-EM maps, followed by manual building in Coot and real-space refinement in Phenix. DNA was assigned as poly(dA) and poly(dT) chains due to its nonspecific binding to the SMC5/6 complex. Secondary structure, base pairing, and stacking restraints were applied during refinement. Model validation was performed with MolProbity in Phenix^89,90^. Data collection and processing, model refinement, and statistics are shown in Table S1. Structural images were generated in UCSF ChimeraX.

## Data and code availability

The cryo-EM maps generated in this study have been deposited in the Electron Microscopy Data Bank (EMDB) under the accession codes EMD-69592, EMD-69596, EMD-69598, EMD-69602, EMD-69616, EMD-69617, EMD-69618, EMD-69619, EMD-69620, EMD-69641, EMD-69642, EMD-69643, EMD-69646, EMD-69650, EMD-69651, EMD-69652, EMD-69653, EMD-69669, EMD-69670, EMD-69672, and EMD-69674. The atomic coordinates have been deposited in the Worldwide Protein Data Bank (wwPDB) under the accession codes PDB_000024KV, PDB_000024LA, PDB_000024MA, PDB_000024MF, PDB_000024MS, and PDB_000047XI.

