## Supplemental Information for "Dynamic Subunit Rewiring Drives DNA Loading and Activation of the Human SMC5/6 Complex"

*E-mail: shizhubing@westlake.edu.cn

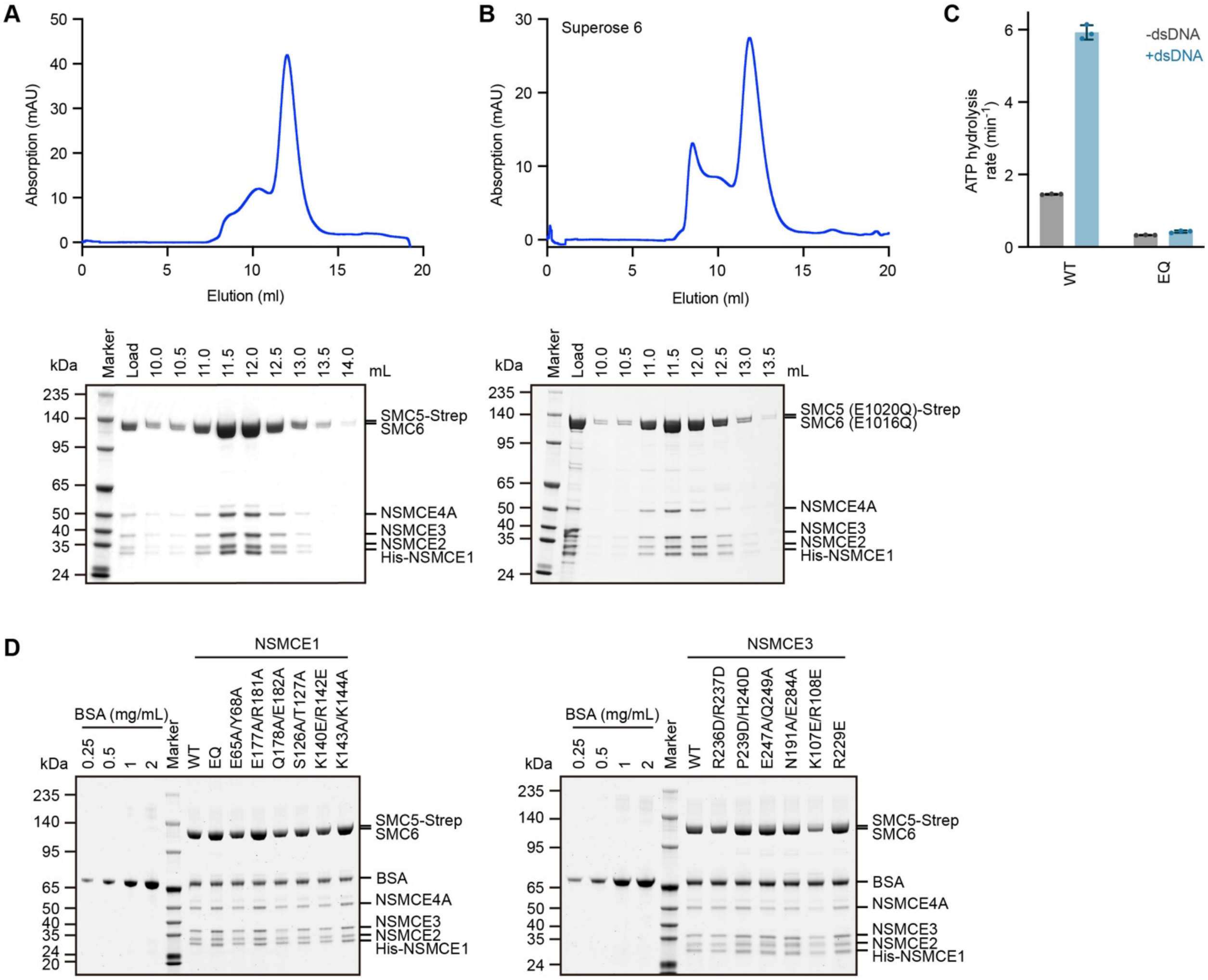

**Figure S1. Purification and ATPase activity of the human SMC5/6 complex.**

(A) Gel filtration chromatography profile and corresponding SDS-PAGE analysis of wild-type human SMC5/6 complex.

(B) Gel filtration profile and SDS-PAGE result of the ATPase-deficient mutant of the human SMC5/6 complex ($SMC5/6^{EQ}$).

(C) ATPase activities of the human SMC5/6 complex and its mutant were measured in the absence and presence of dsDNA. Data are represented as mean ± SD from independent measurements (n = 3).

(D) SDS-PAGE of the human SMC5/6 complex mutants. BSA was added to each sample as loading controls and for concentration quantification.

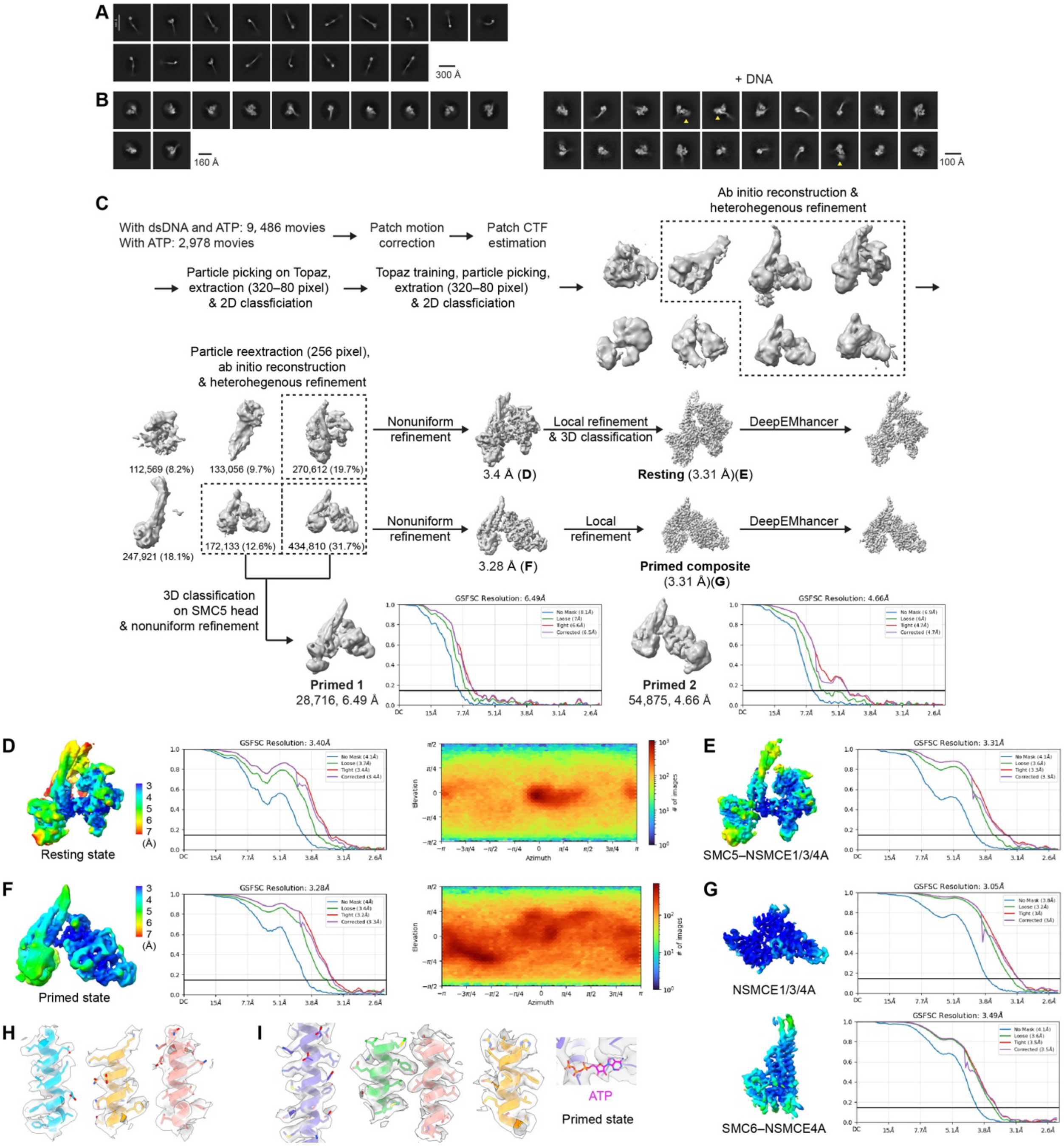

**Figure S2. Cryo-EM data processing for the human SMC5/6 complex in resting and primed states.**

(A) Representative 2D class averages of the human SMC5/6 complex.

(B) Selected 2D class averages for 3D reconstruction. Left: without DNA; right: with DNA. The yellow triangles indicate the additional densities corresponding to SMC5.

(C) Workflow of cryo-EM data processing. Fourier shell correlation (FSC) curves for the reconstruction of the human SMC5/6 complex in the primed state with two conformations were shown.

(D) Local resolution map, FSC curves, and particle distribution for the reconstruction of the human SMC5/6 complex in the resting state.

(E) Local resolution and FSC curves of the locally refined map for the human SMC5/6 complex in the resting state.

(F) Local resolution map, FSC curves, and particle distribution for the reconstruction of the human SMC5/6 complex in the primed state.

(G) Local resolution and FSC curves of the locally refined map for the human SMC5/6 complex in the primed state.

(H and I) Sample cryo-EM densities and corresponding models of the human SMC5/6 complex in the resting (H) and primed (I) states, shown in transparent surface and colored cartoon and stick representations, respectively. SMC5, SMC6, NSMCE1, NSMCE3, and NSMCE4A are colored cyan, slate, green, orange, and salmon, respectively. ATP is colored magenta.

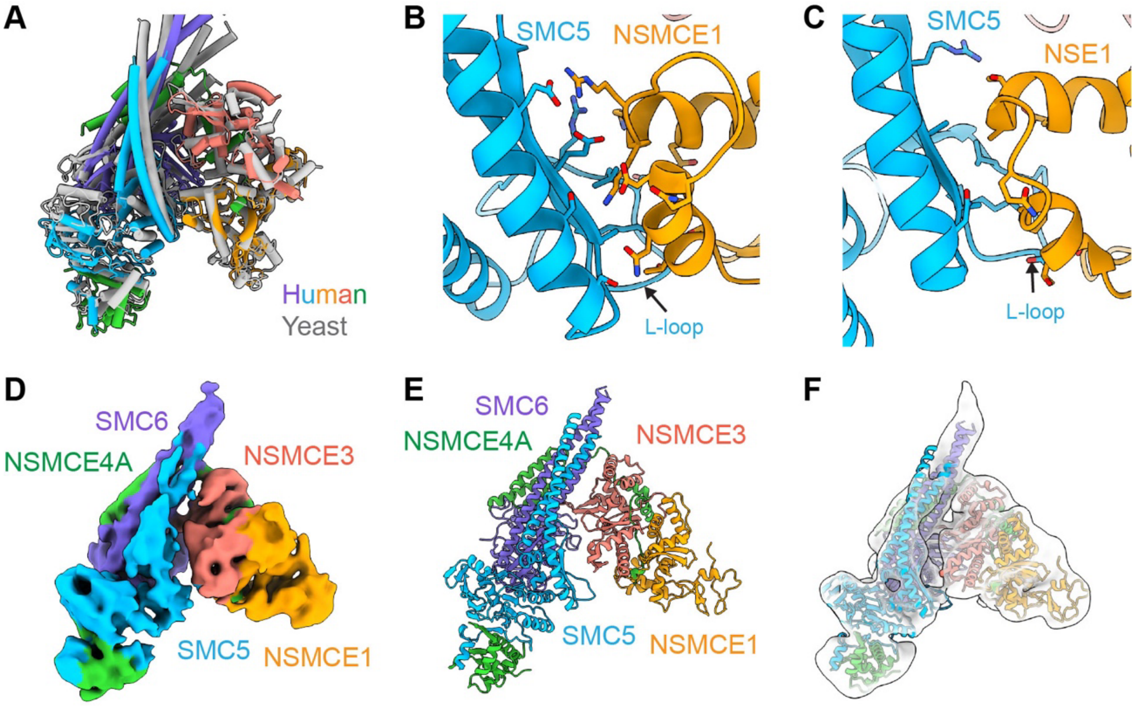

**Figure S3. Structural analysis of SMC5/6 complex in resting and primed states.**

(A) Structural comparison of human and yeast SMC5/6 (PDB ID: 7QCD) complexes. Two structures are aligned on NSMCE1/NSE1.

(B) Interface between SMC5 and NSMCE1 of the human SMC5/6 complex in the resting state.

(C) Interface between SMC5 and NSE1 of the yeast SMC5/6 complex in the resting state (PDB ID: 7QCD).

(D–F) Cryo-EM map (D) and fitted structural model (E) of the human SMC5/6 complex in the primed state with juxtaposed SMC5–SMC6 heads, as well as their overlay (F).

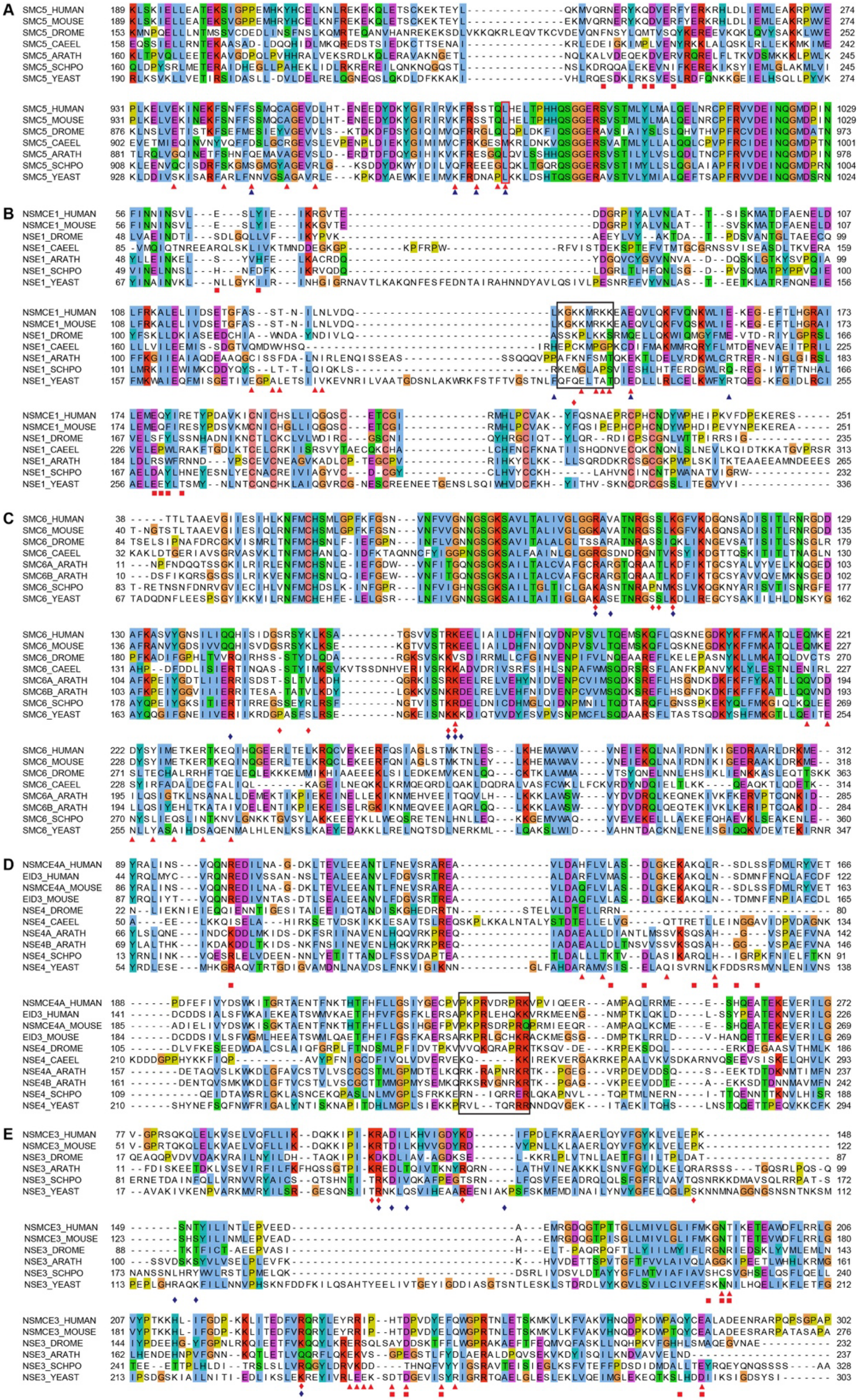

A
SMC5_HUMAN 189 KLSKIELLEATEKSIGPPEMHKYHCELKNLREKEKQLETSCKEKTEYL--------------QKMVQRNERYKQDVERFYERKRHLDLIEMLEAKRPWVE 274
SMC5_MOUSE 189 KLSKIELLEATEKSVGPPEMHRYHCELKNFREKEKQLETSCKEKTEYL--------------EKMVQRNERYKQDVERFYERKRHLDLIEMLEAKRPWVE 274
SMC5_DROME 153 KMNPQELLLNTMSSVCDEDLINSFNSLKQMRTEQANVHANREKEKSDLVKKQKRLEQVTKCVDEVQNFNSYLQMTVSQYKEREEVKQKLQVYSAKKLWVE 252
SMC5_CAEEL 158 EQSSIELLRNTEKAASAD-LDQQHIDLMKQREDSTSIEDKCTTSENAI--------------KRLEDEIGKIMPLVENYRKKLALQSKLRLLEKKMKIME 242
SMC5_ARATH 160 KLTPVQLLEETEKAVGDPQLPVHHRALVEKSRDLKQLERAVAKNGETL--------------NQLKALVDEQEKDVERVRQRELFLTKVDSMKKKLPWLK 245
SMC5_SCHPO 160 QLDPYSRLMETERAIDHEGLLPAHEKLIDLRKREREILQNKNQGQSTL--------------NSLKDRQQALEKEVNIFKEREKIKSYIEMLGLAKMLVI 245
SMC5_YEAST 190 RLKSVKLLVETIRSIDASLL-DVLDELRELQGNEQSLQKDLDFKKAKI--------------VHLRQESDKLRKSVESLRDFQNKKGEIELHSQLLPYVK 274

SMC5_HUMAN 931 PLKELVEKINEKFSNFFSSMQCAGEVDLHT-ENEEDYDKYGIRIRVKFRSSTQLHELTPHHQSGGERSVSTMLYLMALQELNRCPFRVVDEINQGMDPIN 1029
SMC5_MOUSE 931 PLKELVEKINEKFSNFFSSMQCAGEVDLHT-ENEEDYDKYGIRIRVKFRSSTQLHELTPHHQSGGERSVSTMLYLMALQELNRCPFRVVDEINQGMDPIN 1029
SMC5_DROME 876 KLNSLVETISTKFSEFMESIEYVGEVVLS--KTDKDFDSYGIQIMVQFRRGLQLQPLDKFIQSGGERAVSIAIYSLSLQHVTHVPFRCVDEINQGMDATN 973
SMC5_CAEEL 902 EVETMIEQINVNYVQFFDSLGCRGEVSLEVPENPLDIEKYGIMIMVCFRKGESMKRLDNKVQSGGERSVATMLYLLALQQLCPVPFRCIDEINQGMDPTN 1001
SMC5_ARATH 881 TLRQLVGQINETFSHNFQEMAVAGEVSLD--ERDTDFDQYGIHIKVKFRESGQLQVLSSHHQSGGERSVSTILYLVSLQDLTNCPFRVVDEINQGMDPIN 978
SMC5_SCHPO 908 KLEENVQCISDRFSKGMSGMGYAGEVRLG---KSDDYDKWYIDILVQFREEEGLQKLTGQRQSGGERSVSTIMYLLSLQGLAIAPFRIVDEINQGMDPRN 1004
SMC5_YEAST 928 KLDDIVSKISARFARLFNNVGSAGAVRLE---KPKDYAEWKIEIMVKFRDNAPLKKLDSHTQSGGERAVSTVLYMIALQEFTSAPFRVVDEINQGMDSRN 1024

B
NSMCE1_HUMAN 56 FINNINSVL---E---SLYIE---IKRGVTE-----------------------------------DDGRPIYALVNLAT--T--SISKMATDFAENELD 107
NSMCE1_MOUSE 56 FINNINSVL---E---SLYIE---IKKGVTE-----------------------------------DDGRPIYALVNLAT--T--SVSKMATDFAENELD 107
NSE1_DROME 48 LVAEINDTI---SDLGQLLVF---IKYPVK------------------------------------AEEYLVY--AKTDA--T--PDSVANTGLTAEECQ 99
NSE1_CAEEL 85 -VMQIQTNREEARQLSKLIVKTMNDDEGKGP--------KPFRPW----------------RFVISTDEKSPTEFVTMTGCGRNSSVISEASDLTKVERA 159
NSE1_ARATH 48 YLLEINKEL---S---YVHFE---LKACRDQ-----------------------------------YDGQVCYGVVNNVA--D--DQSKLGTKYSVPQIA 99
NSE1_SCHPO 49 VINELNNSL---H---NFDFK---IKRVQDQ-----------------------------------LDGRLTLHFQNLSG--D--PVSQMATPYPPVQIE 100
NSE1_YEAST 67 YINAINVKL---NLLGYKIIR---INHGIGRNAVTLKAKQNFESFEDNTAIRAHNNDYAVLQSIVLPESNRFFVYVNLAS--T--EETKLATRFNQNEIE 156

NSMCE1_HUMAN 108 LFRKALELIIDSETGFAS--ST-N-ILNLVDQ----------------------------LKGKKMRKKEAEQVLQKFVQNKWLIE-KEG-EFTLHGRAI 173
NSMCE1_MOUSE 108 LFRKALELIVDSETGFAS--ST-N-ILNLVDQ----------------------------LKGKKMRKKEAEQVLQKFVQSKWLIE-KEG-EFTLHGRAI 173
NSE1_DROME 100 YFSKLLDKIASEEDCHIA--WNDA-YNDIVLQ----------------------------ASSKPLKKSRMQELLQKWIQMGYFME-VTD-RIYLGPRSL 166
NSE1_CAEEL 160 LLLVILEEMIS-SDGTVQMDWVHSQ---------------------------------IRHEPCKMPGPKCDIFMAKMMRQRYFLMTDENEVAEITPRIL 225
NSE1_ARATH 100 FFKGIIEAIAQDEAAQGCISSFDA-LNIRLENQISSEAS--------------SSQQQVPPAFKNFSMTQKEKTLDELVRDKWLCRTRER-NIGLGIRSL 183
NSE1_SCHPO 101 LMRKIIEWIMKCDDYQYS--LT-T-LQIQKLS----------------------------RKEMGLAPSVIESHLHTFERDGWLRQ-REG-IWTFTNHAL 166
NSE1_YEAST 157 FMKWAIEQFMISGETIVEGPALETSIIVKEVNRILVAATGDSNLAKWRKFSTFTVGSTNLFQFQELTATDIEDLLLRLCELKWFYRTQEG-KFGIDLRCI 255

NSMCE1_HUMAN 174 LEMEQYIRETYPDAVKICNICHSLLIQGQSC---ETCGI------------RMHLPCVAK--YFQSNAEPRCPHCNDYWPHEIPKVFDPEKERES----- 251
NSMCE1_MOUSE 174 LEMEQFIRESYPDSVKMCNICHGLLIQGQSC---ETCGI------------RMHLPCVAK--YFQSIPEPHCPHCNDYWPHDIPEVYNPEKEREA----- 251
NSE1_DROME 167 VELSFYLSSNHADNIKNCTLCKCLVLWDIRC---GSCNI------------QYHRGCIQT--YLQR--RDICPSCGNLWTTPIRRSIG------------ 235
NSE1_CAEEL 226 VELEPWLRAKFTGDLKTCELCRKIISRSVYTAECQKCHA------------LCHFNCFKNATIISHQDNVECQKCNQNLSLNEVLKQIDTKKATGVPRSR 313
NSE1_ARATH 184 LDLRSWFRNND---VPSCEVCNEAGVKADLCP-TEGCPV------------RIHKYCLKK--LLSQRDDKRCSGCGKPWPLSKITKTEAAEEAMNDEEES 265
NSE1_SCHPO 167 AELDAYLHNEYESNLYECNACREIVIAGYVC---D-CGY------------CLHVYCCKH------LAHVNCINCNTPWANATVIGRW------------ 232
NSE1_YEAST 256 AELEEYLTSMY--NLNTCQNCHKLAIQGVRCG-NESCREENEETGENSLSQIWHVDCFKH--YITHV-SKNCDRCGSSLITEGVYVI------------- 336

C
SMC6_HUMAN 38 -----TTLTAAEVGIIESIHLKNFMCHSMLGPFKFGSN---VNFVVGNNGSGKSAVLTALIVGLGGRAVATNRGSSLKGFVKDGQNSADISITLRNRGDD 129
SMC6_MOUSE 40 T-NGTSTLTAAEVGIIESIQLRNFMCHSMLGPFKFGSN---VNFVVGNNGSGKSAVLTALIVGLGGKAVATNRGSSLKGFVKAGQNSADISITLRNRGDD 135
SMC6_DROME 84 TSELSIPNAFDRCGKVISMRLTNFMCHSNLF-IEFGPN---INFLVGNNGSGKSAVITALALGLTSSARATNRASSIQKLIKNGEVSATISITLSNSGLR 179
SMC6_CAEEL 32 KAKLDTGERIAVSGRVASVKLTNFMCHANLQ-IDFKTAQNNCFYIGGPNGSGKSALFAAINLGLGGRGSDNDRGNTVKSYIKDGTTQSKITITLTNAGLN 130
SMC6A_ARATH 11 ---NPFNDQQTSSGKILRIRLENFMCHSNLE-IEFGDW---VNFITGQNGSGKSAILTALCVAFGCRARGTQRAATLKDFIKTGCSYALVYVELKNQGED 103
SMC6B_ARATH 10 ---DSFIKQRSGSGSILRIKVENFMCHSNLQ-IEFGEW---VNFITGQNGSGKSAILTALCVAFGCRARGTQRAATLKDFIKTGCSYAVVQVEMKNSGED 102
SMC6_SCHPO 83 T-RETNSNFDNRVGVIECIHLVNFMCHDSLK-INFGPR---INFVIGHNGSGKSAILTGLTICLGAKASNTNRAPNMKSLVKQGKNYARISVTISNRGFE 177
SMC6_YEAST 67 TADQDNFLEESPSGYIKKVILRNFMCHEHFE-LELGSR---LNFIVGNNGSGKSAILTAITIGLGAKASETNRGSSLKDLIREGCYSAKIILHLDNSKYG 162

SMC6_HUMAN 130 AFKASVYGNSILIQQHISIDGSRSYKLKSA--------TGSVVSTRKEELIAILDHFNIQVDNPVSVLTQEMSKQFLQSKNEGDKYKFFMKATQLEQMKE 221
SMC6_MOUSE 136 AFRANVYGDSIVVQQHISVDGSRSYKLKSE--------KGTVVSTRKEELIAILDHFNIQVDNPVSVLTQEMSKQFLQSKNEGDKYKFFMKATQLEQMKE 227
SMC6_DROME 180 PFKADIFGPHLTVVRQIRHSS-STYDLQDA--------RGKSVSKKVSDIRRMLLCFGINVENPIFVLNQEAAREFLKELEPASNYKLLMKATQLDVCTS 270
SMC6_CAEEL 131 AHP--DFDDLISIERTINQAS-STYIMKSVKVTSSDNHVERIVSRKKADVDRIVSRFSIHLSNPAFWMSQDRSRSFLANFKPANVYKLYLESTNLENIRL 227
SMC6A_ARATH 104 AFKPEIYGDTLIIERRISDST-SLTVLKDH--------QGRKISSRKEELRELVEHYNIDVENPCVIMSQDKSREFLHSGNDKDKFKFFYKATLLQQVDD 194
SMC6B_ARATH 103 AFKPEIYGGVIIIERRITESA-TATVLKDY--------LGKKVSNKRDELRELVEHFNIDVENPCVVMSQDKSREFLHSGNDKDKFKFFFKATLLQQVND 193
SMC6_SCHPO 178 AYQPEIYGKSITIERTIRREGSSEYRLRSF--------NGTVISTKRDELDNICDHMGLQIDNPMNILTQDTARQFLGNSSPKEKYQLFMKGIQLKQLEE 269
SMC6_YEAST 163 AYQQGIFGNEIIVERIIKRDGPASFSLRSE--------NGKEISNKKKDIQTVVDYFSVPVSNPMCFLSQDAARSFLTASTSQDKYSHFMKGTLLQEITE 254

SMC6_HUMAN 222 DYSYIMETKERTKEQIHQGEERLTELKRQCVEKEERFQSIAGLSTMKTNLES---LKHEMAWAV----VNEIEKQLNAIRDNIKIGEDRAARLDRKME-- 312
SMC6_MOUSE 228 DYSYIMETKERTKEQINQGEERLTELKRQCLEKEERFQNIAGLSTMKTNLEY---LKHEMAWAV----VNEIEKQLNAIRDNIKIGEERAAKLDRKME-- 318
SMC6_DROME 271 SLTECHALRRHFTQELEQLEKKKEMMIKHIAAEEEKLSILEDKEMVKENLQQ---CKTKLAWMA----VTSYQNELNNLEHSIKLIENKKASLEQTTSKK 363
SMC6_CAEEL 228 SYIRFADALDECFALIQL-------KAGEILNEQKKLKRMQEQRDLQAKLDQDRALVASFCWKLLFCKVRDYNDQIELTLKK----QEAQKTLQDETK-- 314
SMC6A_ARATH 195 ILQSIGTKLNSANALLDEMEKTIKPIEKEINELLEKIKNMEHVEEITQQVLH---LKKKLAWSW----VYDVDRQLKEQNEKIVKFKERVPTCQNKID-- 285
SMC6B_ARATH 194 LLQSIYEHLTKATAIVDELENTIKPIEKEISELRGKIKNMEQVEEIAQRLQQ---LKKKLAWSW----VYDVDRQLQEQTEKIVKLKERIPTCQAKID-- 284
SMC6_SCHPO 270 NYSLIEQSLINTKNVLGNKKTGVSYLAKKEEEYKLLWEQSRETENLHNLLEQ---KKGEMVWAQ----VVEVEKELLLAEKEFQHAEVKLSEAKENLE-- 360
SMC6_YEAST 255 NLLYASAIHDSAQENMALHLENLKSLKAEYEDAKKLLRELNQTSDLNERKML---LQAKSLWID----VAHNTDACKNLENEISGIQQKVDEVTEKIRNR 347

D
NSMCE4A_HUMAN 89 YRALINS---VQQNREDILNA-G-DKLTEVLEEANTLFNEVSRAREA-------------VLDAHFLVLAS--DLGKEKAKQLR--SDLSSFDMLRYVET 166
EID3_HUMAN 44 YRQLMYC---VRQNREDIVSSAN-NSLTEALEEANVLFDGVSRTREA-------------ALDARFLVMAS--DLGKEKAKQLN--SDMNFFNQLAFCDF 122
NSMCE4A_MOUSE 86 YRALINS---VQQNREDILNA-G-DKLTEVLEEANTLFNEVSRAREA-------------VLDAQFLVLAS--DLGKEKAKQLR--SDLSSFDMLRYVET 163
EID3_MOUSE 87 YRQLIYT---VQQNREDIVNTAS-DTLSEALEEANVLFDGVSRTREA-------------ALDAQFLVLAS--DLGKEKAKQLN--TDMNFFNPIAFCDL 165
NSE4_DROME 22 N--LIEKNIEIEQQIENNTIGESITAIEEIIQTANDISKGHEDRRTN---------STELVLDTELLRRN------------------------------ 80
NSE4_CAEEL 50 A----EE---LKKQISELA---HIRKSETVDSKIKKLESAVTSLREQSKPLKKALNTALYSTDTELLELVG-----QTTRETLLEINGGAVIDPVDAGNK 134
NSE4A_ARATH 66 YLSLQNE---INDCKDDLMKIDS-DKFSRIINAVENLHQQVRKPREQ-------------IADAEALLDIANTLMSSVKSQSAH---G---VSPAEFVNA 142
NSE4B_ARATH 69 YLALTHK---IKDAKDDLTKIDS-NKFNSIINEVENLHQKVRKPREQ-------------IADAEALLDLTNSVVSSVKSQSAH--GG---VSPAEFVNA 146
NSE4_SCHPO 13 YRNLINK---VQESRLELVDEEN-NNLYETITTANDLFSSVDAPTEA-------------TLDALLLTKTV--DLASIKARQLH--IGRPKFNIELFTKN 91
NSE4_YEAST 54 YRDLESE---MHKGRAQVTRTGDIGVAMDNLNAVDSLFNKVIGIKNN----------GLFAHDARAMVSIS--ELAQISVRNLKFDDSRSMVNLENIVNS 138

NSMCE4A_HUMAN 188 ------PDFEFIVYDSWKITGRTAENTFNKTHTFHFLLGSIYGECPVPKPRVDRPRKVPVIQEER---AMPAQLRRME----E--SHQEATEKEVERILG 272
EID3_HUMAN 141 ------DCDDSIALSFWKAIEKEATSWMVKAETFHFVFGSFKLERSAPKPRLEHQKKVRKMEENG---NMPTKLQKLD----L-SSYPEATEKNVERILG 226
NSMCE4A_MOUSE 185 ------ADIELIVYDSWKISGKTAENTFNKTHTFHFLLGSIHGEFPVPKPRSDRPRQPRMIEEQR---AMPAQLKCME----E--SHQEATEKEVERILG 269
EID3_MOUSE 184 ------DCDDSIVLSFWGMLHEEATSWMLQAETFHFIFGSFKAERSARKPRLGCHKRACKMEGSG---DMPTKLRRLD----V-HANQETTEKEVERILG 269
NSE4_DROME 105 ------DLVFKESEEDWDALCSLAIQFGRPLFTNDSMLPFIDVTPKVVVQKQRAPRKTKSQV-DE---KRPEKSDQL--------ERKDEGAASVTHMLK 186
NSE4_CAEEL 210 KDDDGPPHYKKFIQP----------AVYPFNIGCDFIVQLVDVERVEKQ------KKIREKVERGAKRKEPAALVKVSDKARNVQSEEVSISKELQHVLK 293
NSE4A_ARATH 157 -------DETAQVSLKWKDLGFAVCSTVLVSCGCSTMLGPMDTELKQRK-RAPNRKRTK--PGEG---VRPDEVDDSQ----S--EEKTDTDKNMTIMFN 237
NSE4B_ARATH 161 -------DENTQVSMKWKDLGFTVCSTVLVSCGCTTMMGPMYSEMKQRKSRVGNRKRTK--PGAG---VKPEEVDDTE----A--EKKSDTDNNMAVMFN 242
NSE4_SCHPO 109 ----------QEIDTAWSRLGKLASNCEKQPASLNLMVGPLSFRKKERN--IQRRERLQKAPNVL---TQPTMLNERN----I-TTQENNTTKNVLHISR 188
NSE4_YEAST 210 ------SHYNEFSQFNWFRIGALYNTISKNAPITDHLMGPLSIEKKPRVL--TQRRRNNDQVGEK---ITAEKITQHS----LNSTQQETTPEQVKKCFK 294

E
NSMCE3_HUMAN 77 V-GPRSQKQLELKVSELVQFLLIK--DQKKIPI-KRADILKHVIGDYKD------IFPDLFKRAAERLQYVFGYKLVELEPK------------------ 148
NSMCE3_MOUSE 51 V-GPRTQKQLELKVAELVQFLLIK--DQKKIPI-KRTDILKHVVGDYRD------VYPNLLKLAAERLQYVFGYKLVELEPK------------------ 122
NSE3_DROME 17 QEAQQPVDVVDAKVRAILNYILDH--TAQKIPI-KDKDLIAV-AGDKSE------L-KKRLPLVTNLLAETFGIILTPLDAT------------------ 87
NSE3_ARATH 11 --FDISKEETDKLVSEVIRFILFKFHQSSGTPI-KREDLTQIVTKNYRQRN----LATHVINEAKKKLSNVFGYDLKELQRARSSS---TGQSRLPQS-Q 99
NSE3_SCHPO 81 ERNETDAINFQLLVRNVVRYAICS--QTSHNTI-TRKDIVQKAFPEGTSRN----LFQSVFEEADRQLQLSFGFRLVAVTQSNRKKDMAVSQLRRPAT-S 172
NSE3_YEAST 17 --AVAKIVKENPVARKMVRYILSR--GESQNSIITRNKLQSVIHEAAREENIAKPSFSKMFMDINAILYNVYGFELQGLPSKNNMNAGGNGSNSNTNKSM 112

NSMCE3_HUMAN 149 -------SNTYILINTLEPVEED--------------------------------A---EMRGDQGTPTTGLLMIVLGLIFMKGNTIKETEAWDFLRRLG 206
NSMCE3_MOUSE 123 -------SHSYILINMLEPVEAD--------------------------------A---EMRGDQGTPISGLLMIVLGLIFMKGNTITETEVWDFLRRLG 180
NSE3_DROME 88 -------TKTFICT-AEEPVASI--------------------------------H---ELT-PAQRPQFTLLYIILMYIFLRGNRIEDSKLYVMLEMLN 143
NSE3_ARATH 100 ---SSVDSKSYVLVSELPLEVFK--------------------------------K---HVVDETTSPVTGFTFVVLAIVQLAGGKIPEETLWHHLKRMG 161
NSE3_SCHPO 173 NANSSNLHRYWVLRSTLPMELQK--------------------------------DSRLIVDSVLDTAYYGFLMTVIAFIAVSHCSVGHSELQSFLQELL 240
NSE3_YEAST 113 PEPLGHRAQKFILLNNVPHSKNFDDFKILQSAHTYEELIVTGEYIGDDIASGTSNTLESKLSTDRDLVYKGVLSVILCIVFFSKNNILHQELIKFLETFG 212

NSMCE3_HUMAN 207 VYPTKKHL-IFGDP-KKLITEDFVRQRYLEYRRIP--HTDPVDYEFQWGPRTNLETSKMKVLKFVAKVHNQDPKDWPAQYCEALADEENRARPQPSGPAP 302
NSMCE3_MOUSE 181 VYPTKKHL-IFGDP-KKLITEDFVRQRYLEYRRIP--HTDPVDYELQWGPRTNLETSKMKVLKFVAKVHNQDPKDWPTQYCEALADEESRARPATASAPA 276
NSE3_DROME 144 IYPDEEHG-YFGPNLRKQIEETFVKQQYLKRERSQLSAYDDSKTFFLWGPRAKAEFTFEQMVQFASKLLNQHPKVFGHHLSMAQEGVNAE---------- 232
NSE3_ARATH 162 LHENDEHNPVFGNN--KQTLETLVQQRFLQKEKVS--GPEGSTLFYDLAERALDPQVSEKVKDYISQILKNDVAVVELND-------------------- 237
NSE3_SCHPO 241 TEE--ETTPLHLDI--TRSLSLLVRQGYLDRVKDD----THNQFVYYIGSRAVTEISIEGLKSFVTEFFPDSDIDMDALLTEYRQEYQNQSSSS----AA 328
NSE3_YEAST 213 IPSDGSKIAILNITI-EDLIKSLEKREYIVRLEEK-SDTDGEVISYRIGRRTQAELGLESLEKLVQEIMGLEKEQTKSLHDDIIKSIGDSYSI------- 303

**Figure S4. Sequence alignments of the SMC5/6 complex components across species.**

(A–E) Sequence alignments of SMC5 (A), NSMCE1/NSE1 (B), SMC6 (C), NSMCE4/NSE4 (D) and NSMCE3 (E) from human, mouse, *Drosophila melanogaster* (DROME), *Caenorhabditis elegans* (CAEEL), *Arabidopsis thaliana* (ARATH), *Schizosaccharomyces pombe* (SCHPO) and *Saccharomyces cerevisiae* (YEAST) were performed with Clustal Omega[91] and viewed in JalView[92]. Interface residues in human and yeast SMC5/6 complexes in DNA-free states are indicated by red and blue triangles, respectively. DNA-binding residues in human and yeast SMC5/6 complexes in the DNA-clamped state are indicated by red and blue diamonds, respectively. Residues at inter-subunit interfaces of human and yeast SMC5/6 complexes in the DNA-clamped state are indicated by red and blue squares, respectively. Basic segments in NSMCE1 and basic linkers in NSMCE4/NSE4 mentioned in the main text are boxed.

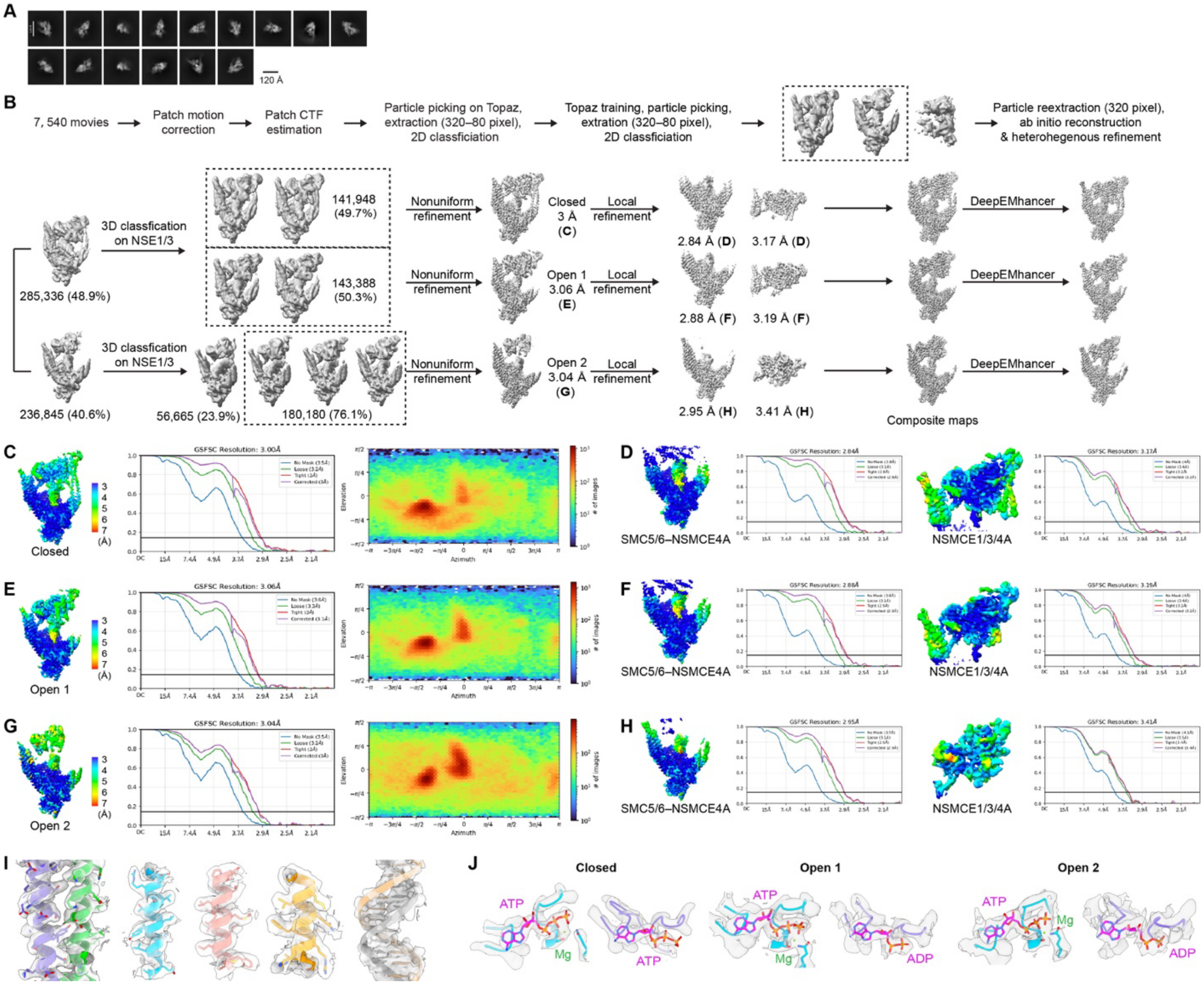

**Figure S5. Cryo-EM data processing of the human SMC5/6 complex in the DNA-clamped state.**

(A) Selected 2D class averages used for 3D reconstruction.

(B) Workflow of cryo-EM data processing.

(C) Local resolution map, FSC curves, and particle distribution for the 3D reconstruction of the human SMC5/6 complex in the DNA-clamped state with closed conformation.

(D) Local resolution and FSC curves of the locally refined map for the human SMC5/6 complex in the DNA-clamped state with closed conformation.

(E) Local resolution map, FSC curves, and particle distribution for the 3D reconstruction of the human SMC5/6 complex in the DNA-clamped state with open conformation 1.

(F) Local resolution and FSC curves of the locally refined map for the human SMC5/6 complex in the DNA-clamped state with open conformation 1.

(G) Local resolution map, FSC curves, and particle distribution for the 3D reconstruction of the human SMC5/6 complex in the DNA-clamped state with open conformation 2.

(H) Local resolution and FSC curves of the locally refined map for the human SMC5/6 complex in the DNA-clamped state with open conformation 2.

(I) Sample cryo-EM densities and corresponding models of the human SMC5/6 complex in the DNA-clamped state with closed conformation, shown in transparent surface and colored cartoon and stick representations, respectively. SMC5, SMC6, NSMCE1, NSMCE3, and NSMCE4A are colored cyan, slate, green, orange, and salmon, respectively. Two strands of the DNA are colored gray and tan.

(J) Cryo-EM densities of nucleotides in the DNA-clamped state.

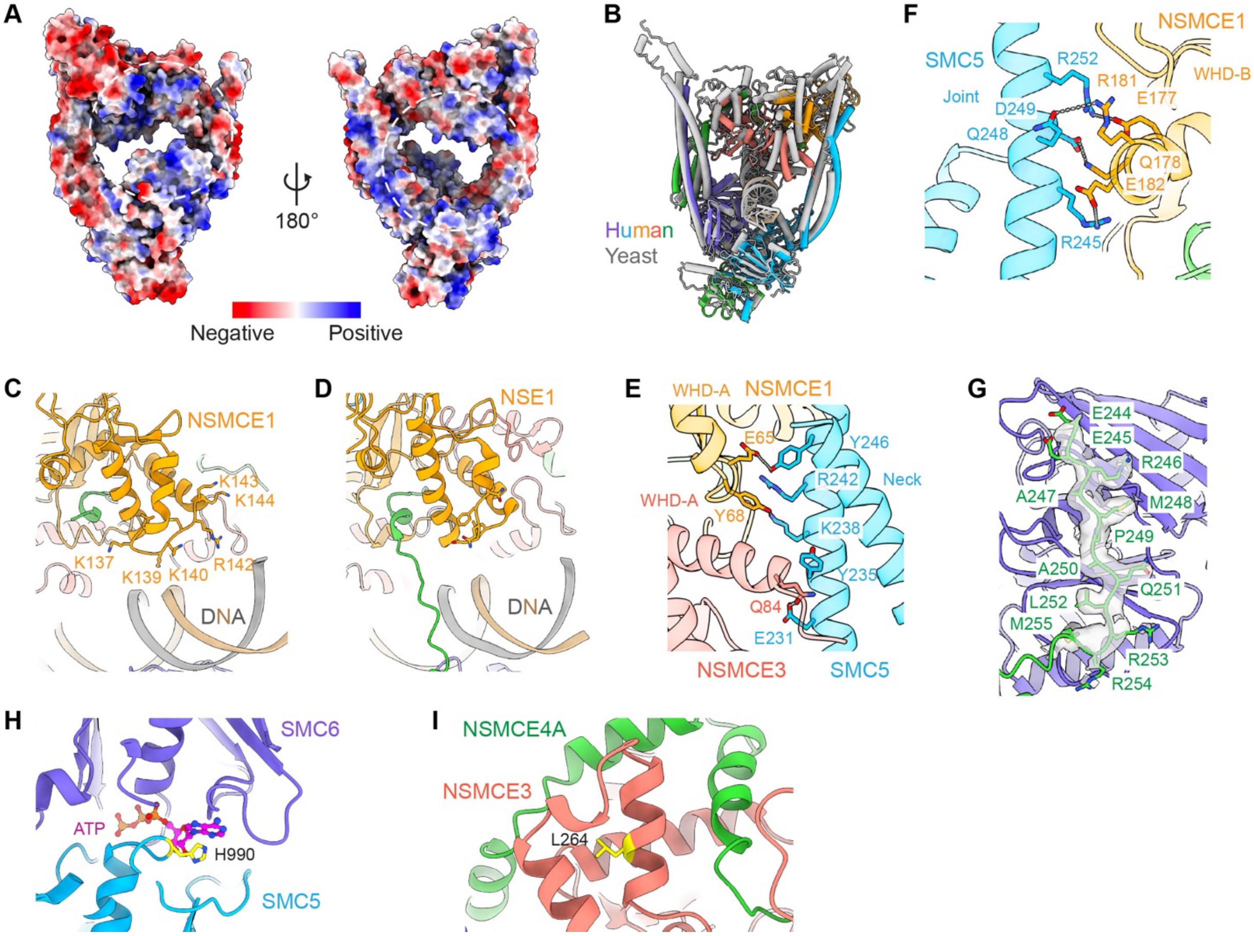

**Figure S6. Structural analysis of the human SMC5/6 complex in DNA-clamped state.**

(A) Surface electrostatic potential of the human SMC5/6 complex in the DNA-clamped state with closed conformation. The DNA-binding chamber is circled with white dashed lines.

(B) Structural comparison of human and yeast SMC5/6 (PDB ID: 7TVE) complexes. Two structures are aligned on SMC6.

(C) Close-up view of NSMCE1 interaction with DNA in the human SMC5/6 complex.

(D) Position of NSE1 relative to DNA in the yeast SMC5/6 complex (PDB ID: 7TVE).

(E) Close-up view of the interface between NSMCE1–NSMCE3 WHD-As and the SMC5 neck in the DNA-clamped state with closed conformation.

(F) Close-up view of the interface between the NSMCE1 WHD-B and the SMC5 joint in the DNA-clamped state with closed conformation.

(G) Cryo-EM density and corresponding structural model of the NSMCE4A linker that binds to the SMC5 head are shown as transparent surfaces and stick representation, respectively.

(H) SMC5 H990 directly interacts with ATP. The disease mutation H990D would impair ATP binding.

(I) L264 in NSMCE3 WHD-B. The disease mutation L264F would affect protein folding.

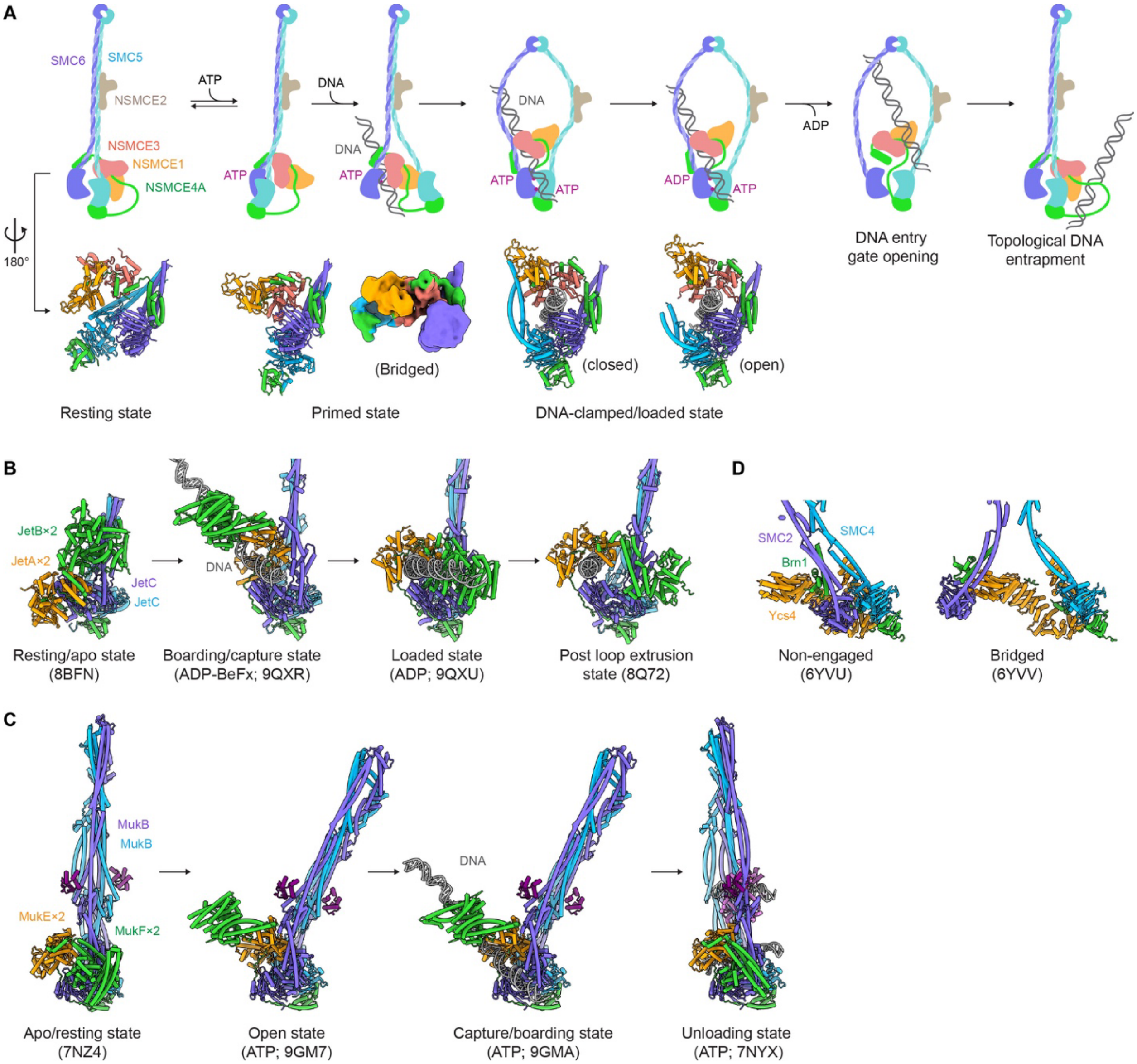

**Figure S7. Structures of SMC complexes and models for DNA loading and entrapment.**

(A) A tentative model for DNA entrapment by SMC5/6 complex. Upon ATP binding, SMC5/6 complex transitions from the resting to the primed state through rotation of the NSMCE1–NSMCE3 dimer, priming the complex for DNA capture in the bridged state. A DNA segment is clamped in the lower compartment formed by the SMC6 and NSMCE subunits. Asymmetric ATP hydrolysis at the SMC6 head side leads to the opening of the gate between the SMC5 coiled-coil arm and the NSMCE1–NSMCE3 dimer, allowing DNA sliding in the central chamber. Subsequent full hydrolysis of two ATPs drives the opening of the SMC6–NSMCE4A interface, allowing DNA entry into the SMC–kleisin ring. Reclosure of this gate establishes topological entrapment of DNA. Realignment of the SMC coiled-coil arms and the return of the complex to the resting state promote eventual entrapment of DNA in the compartment formed by the NSMCE4A-tethered SMC5 head and the NSMCE1–NSMCE3 dimer. The structures reported in this study are shown below.

(B) Structures of JetABC in different captured states (PDB IDs: 8BFN, 8Q72, 9QXR and 9QXU), aligned on v-SMC head (slate). Only a single JetABC is shown.

(C) Structures of MukBEF in different captured states (PDB IDs: 7NYX, 7NZ4, 9GM7 and 9GMA), aligned on v-SMC head (slate). Only a single MukBEF is shown.

(D) Structure of yeast condensin in different captured states (PDB IDs: 6YVU and 6YVV), aligned on SMC4 head. Only the head region is shown.

**Table S1. Cryo-EM data collection, structure refinement and validation statistics of the human SMC5/6 complex.**

| **Dataset** | **Human SMC5/6 complex with DNA and ATP** | | | |
| --- | --- | --- | --- | --- |
| **Structure** | Resting state | Primed state, all | Primed state, 1 | Primed state, 2 |
| **EMDB** | EMD-69592,<br>EMD-69596,<br>EMD-69598 | EMD-69602,<br>EMD-69616,<br>EMD-69617,<br>EMD-69618 | EMD-69619 | EMD-69620 |
| **PDB** | 24KV | 24LA | | |
| **Data collection and processing** | | | | |
| Magnification | 105,000× | | | |
| Voltage (kV) | 300 | | | |
| Electron exposure ($e^{–}/Å^2$) | 50 | | | |
| Defocus range (μm) | -1.4 – -2.0 | | | |
| Pixel size (Å) | 1.2 | | | |
| Symmetry imposed | C1 | C1 | C1 | C1 |
| Final particle images (no.) | 270,612 | 434,810 | 28,716 | 54,875 |
| Map resolution (Å) | 3.40 | 3.28 | 6.49 | 4.66 |
| FSC threshold | 0.143 | 0.143 | 0.143 | 0.143 |
| **Refinement** | | | | |
| Model resolution (Å) | 3.4/3.9 | 3.3/3.3 | | |
| FSC threshold | 0.143/0.5 | 0.143/0.5 | | |
| Map sharpening *B* factor ($Å^2$) | -100 | -100 | | |
| Model composition | | | | |
| Non-hydrogen atoms | 12,116 | 7,947 | | |
| Protein residues | 1,489 | 974 | | |
| Nucleotides | 0 | 1 | | |
| Ligands | 2 | 2 | | |
| *B* factors ($Å^2$) | | | | |
| Protein | 132.05 | 81.00 | | |
| Nucleotide | NA | NA | | |
| Ligand | 173.13 | 123.75 | | |
| R.m.s. deviations | | | | |
| Bond lengths (Å) | 0.004 | 0.003 | | |
| Bond angles (°) | 0.821 | 0.710 | | |
| Validation | | | | |
| MolProbity score | 1.71 | 1.66 | | |
| Clashscore | 8.49 | 4.72 | | |
| Poor rotamers (%) | 0．00 | 0.00 | | |
| Ramachandran plot | | | | |
| Favored (%) | 96.26 | 93.75 | | |
| Allowed (%) | 3.74 | 6.25 | | |
| Disallowed (%) | 0.00 | 0.00 | | |

**Table S2. Cryo-EM data collection, structure refinement and validation statistics of the human SMC5/$6^{EQ}$ complex with DNA and ATP.**

| **Dataset** | **Human SMC5/$6^{EQ}$ complex with DNA and ATP** | | |
| --- | --- | --- | --- |
| **Structure** | DNA-clamped state, closed | DNA-clamped state, open 1 | DNA-clamped state, open 2 |
| **EMDB** | EMD-69641, EMD-69642, EMD-69643, EMD-69646 | EMD-69669, EMD-69670, EMD-69672, EMD-69674 | EMD-69650, EMD-69651, EMD-69652, EMD-69653 |
| **PDB** | 24MA | 24MS | 24MF |
| **Data collection and processing** | | | |
| Magnification | 130,000× | | |
| Voltage (kV) | 300 | | |
| Electron exposure ($e^{–}/Å^2$) | 50 | | |
| Defocus range (μm) | -1.4 – -2.0 | | |
| Pixel size (Å) | 0.92 | | |
| Symmetry imposed | C1 | C1 | C1 |
| Final particle images (no.) | 141,948 | 143,388 | 180,180 |
| Map resolution (Å) | 3.00 | 3.06 | 3.04 |
| FSC threshold | 0.143 | 0.143 | 0.143 |
| **Refinement** | | | |
| Model resolution (Å) | 3.0/3.0 | 3.0/3.0 | 3.0/3.3 |
| FSC threshold | 0.143/0.5 | 0.143/0.5 | 0.143/0.5 |
| Map sharpening *B* factor ($Å^2$) | -50 | -60 | -75 |
| Model composition | | | |
| Non-hydrogen atoms | 13,495 | 13,047 | 13,140 |
| Protein residues | 1521 | 1471 | 1484 |
| Nucleotides | 50 | 50 | 50 |
| Ligands | 5 | 5 | 5 |
| *B* factors ($Å^2$) | | | |
| Protein | 79.13 | 76.70 | 79.54 |
| Nucleotide | 107.57 | 232.24 | 226.52 |
| Ligand | 51.59 | 55.52 | 44.14 |
| R.m.s. deviations | | | |
| Bond lengths (Å) | 0.004 | 0.004 | 0.004 |
| Bond angles (°) | 0.802 | 0.826 | 0.885 |
| Validation | | | |
| MolProbity score | 1.74 | 1.84 | 1.92 |
| Clashscore | 7.69 | 8.58 | 9.68 |
| Poor rotamers (%) | 0.00 | 0.00 | 0.00 |
| Ramachandran plot | | | |
| Favored (%) | 95.46 | 94.48 | 93.91 |
| Allowed (%) | 4.54 | 5.52 | 5.95 |
| Disallowed (%) | 0.00 | 0.00 | 0.14 |

**Video S1. 3D variability analysis of the human SMC5/6 complex in the resting state.**

**Video S2. 3D variability analysis of the human SMC5/6 complex in the primed state.**

**Video S3. 3D variability analysis of the human SMC5/6 complex in the DNA-clamped state.**

**Video S4. Morph of the human SMC5/6 complex when transitioning from the resting to primed state conformation 1.**

**Video S5. Morph of the human SMC5/6 complex when transitioning from the primed conformation 1 to the closed DNA-clamped state.**
